# Chromosome-level genome assembly and new official gene set for the milkweed bug *Oncopeltus fasciatus*, an eco-evo-devo research model

**DOI:** 10.64898/2026.12.11.773262

**Authors:** Christopher B. Cunningham, Monica F. Poelchau, Itai V. Fein, Nirakar Panda, Amanda M. Cooksey, Ariel D. Chipman, Elizabeth C. McKinney, Richard J. Stancliffe, Katie Reding, Leslie Pick, Sheina B. Sim, Scott M. Geib, Renee L. Corpuz, Angela N. Kauwe, Allen J. Moore, Alvin M. Simmons, Anna K. Childers, Kristen A. Panfilio

**Affiliations:** Department of Entomology, University of Georgia, Athens, Georgia 30602, USA; United States Department of Agriculture (USDA), Agricultural Research Service (ARS), National Agricultural Library, Beltsville, Maryland 20705, USA; Department of Ecology, Evolution and Behavior, The Alexander Silberman Institute of Life Sciences, The Hebrew University of Jerusalem, Edmond J. Safra Campus, Givat Ram, 9190401 Jerusalem, Israel; Department of Molecular Genetics, Institute of Biology, University of Hohenheim, Garbenstr. 30, 70599 Stuttgart, Germany; School of Animal and Comparative Biomedical Sciences, University of Arizona, 1117 E. Lowell St., Tucson, Arizona 85721, USA; School of Physics, H.H. Wills Physics Laboratory, University of Bristol, Bristol, BS8 1TL, United Kingdom; Department of Entomology, University of Maryland, 4291 Fieldhouse Dr., College Park, MD 20742, USA; USDA-ARS, Tropical Pest Genetics and Molecular Biology Research Unit, Hilo, Hawaii 96720, USA; USDA-ARS, US Vegetable Laboratory, Entomology, Charleston, South Carolina, USA; USDA-ARS, Bee Research Laboratory, Beltsville Agricultural Research Center, Beltsville, Maryland 20705, USA

**Keywords:** insect, genome browser, tandem gene duplication, isoform filtering, manual curation, gene family evolution

## Abstract

The milkweed bug *Oncopeltus fasciatus* is a well-established research model for phytophagous true bugs (Hemiptera: Heteroptera), and more generally for hemimetabolous insects. Recent progress in tool development and resources supports functional investigations ranging from developmental genetics and molecular evolution to eco-physiological trade-offs. Yet, its genome and official gene set (OGS) have thus far been represented by a fragmented, draft-quality assembly. Here, we present a new chromosome-scale genome assembly ihOncFasc1.1, based on long read and Hi-C gDNA data, and accompanying gene set OGSv2.0, through rigorous integration of filtered automatic gene annotation and manual curation. We recover the expected seven autosomes and identify the X and Y sex chromosomes. All nine chromosomes include a hemipteran-specific telomere repeat variant, with potentially telomere-to-telomere assembly for six of these. Long-read sequencing also supports the assembly of previously undocumented tandem paralogues, likely capturing recent gene births. Gene curation confirms high levels of contiguity and synteny, including for large, multi-exonic loci as well as histone and *hsp70* clusters. We also recover the complete mitochondrial genome and gene set, including confirmation of the mitochondrial translation code in this species. Altogether, we present a high-quality new genomic resource, supported by a dedicated genome browser hosted at the i5k Workspace@NAL, to foster ongoing research on this key insect species. We also discuss insights arising for tuning EGAPx annotations to hemipteran-specific genome features as well as both benefits and challenges of long read sequencing data, particularly for rapidly-evolving, tandemly clustered gene families.

## INTRODUCTION

*Oncopeltus fasciatus*, the large milkweed bug, is a key hemimetabolous research model for physiology, development, ecology, and evolution [1-4], with microbiome and tissue-specific transcriptome resources [5-7]. It is also amenable to functional methodologies including RNAi and CRISPR-based genome editing [5, 8, 9]. For comparative genomics, *O. fasciatus* is well embedded with other hemipteran species with sequenced genomes (Fig. 1A-B; [10-12]), and it is a reference species for closely related seed bugs that lack genomic resources (*e*.*g*., [13, 14]). The previous short-read genome assembly and official gene set (OGS) [5] have supported functional studies and expression screens (*e*.*g*., [8, 15, 16]) as well as insect genome evolution investigations (*e*.*g*., [17]). However, these resources are draft-quality and not readily findable in public repositories.

**Figure 1.**
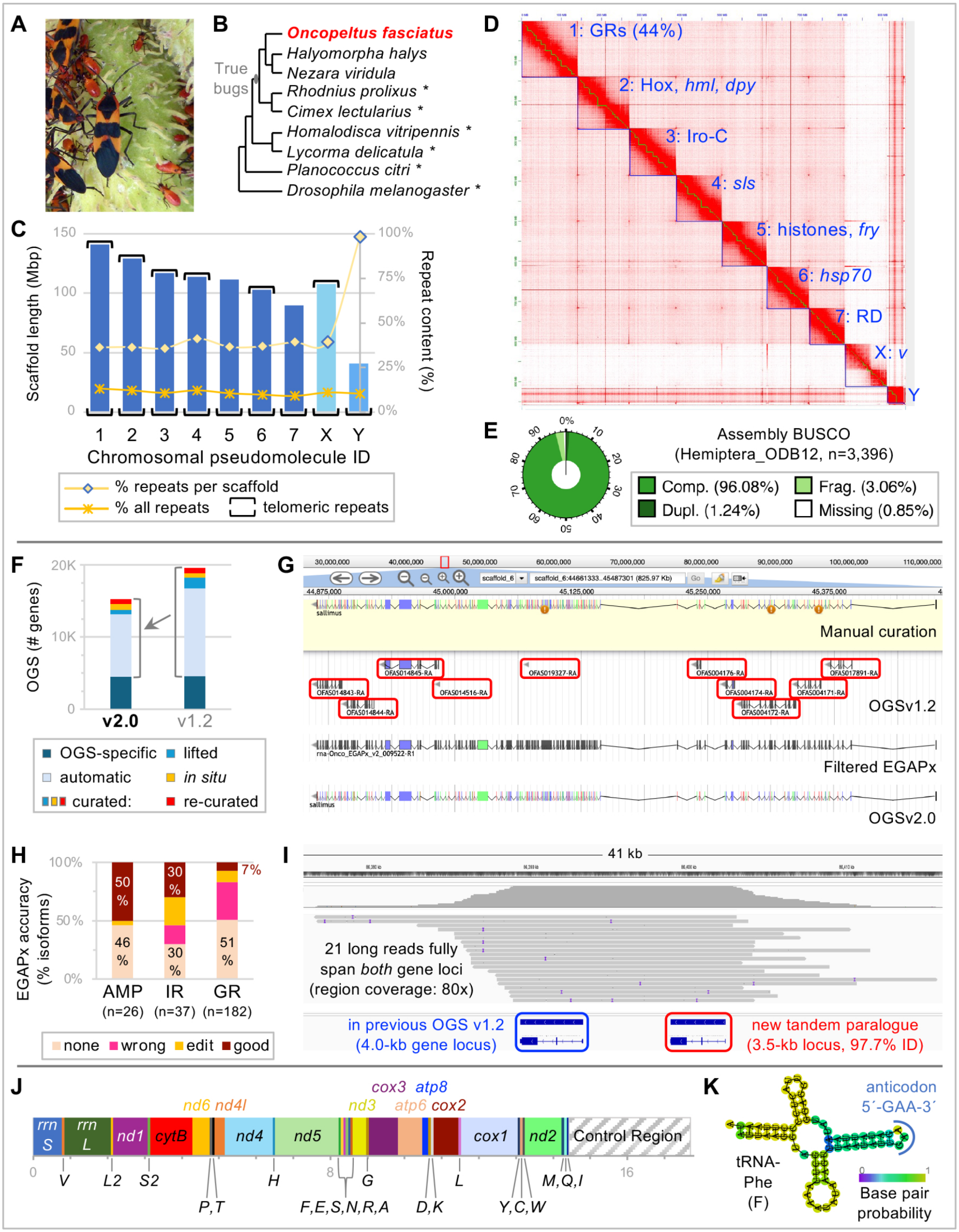
Structure and gene set composition in the new *O. fasciatus* genome assembly. **(A-B)** Organismal and phylogenetic context. (A) Adult and nymphs on a milkweed seed pod. (B) Cladogram of *O. fasciatus*, selected Hemiptera, and *D. melanogaster*; asterisks indicate species whose gene sets were used as evidence for automatic gene annotation. **(C-E)** Assembly structure and quality. (C) Chromosomal pseudomolecule length and relative repeat content, with terminal telomeric repeats indicated. (D) Assembly Hi-C contact map, with notable genes and gene clusters indicated. (E) Assembly-level BUSCO metrics. **(F-I)** OGSv2.0 key features. (F) Comparison of the former OGSv1.2 and new OGSv2.0 for gene count and classification as OGS-specific, shared automatic predictions, or manually curated (“lifted”, curated in the other OGS; *“in situ”*, curated against the assembly of the given OGS; “re-curated”, verified in both gene sets). Brackets and arrow indicate the retained fraction of the previous OGS, even with a reduced gene count. (G) Genome browser interface at the i5K@NAL Workspace [50], depicting how ten automatic OGSv1.2 models (red boxes) were subsumed into a single, complete OGSv2.0 model for the 170-exon gene *sls*. (H) EGAPx annotation performance for selected gene families that were comprehensively manually curated in the OGSv2.0: “none”, no model predicted; “wrong”, substantially erroneous gene structure; “edit”, reasonably accurate models that required moderate manual correction; “good”, models that were sufficiently accurate as-is. (I) High-accuracy long-read gDNA coverage supports highly similar tandemly duplicated paralogues (97.7% cDNA identity). **(J-K)** Mitogenome. (J) Mitochondrial gene order and size (in kb), labeled for the rRNA and protein-coding genes (upper), with tRNAs denoted by the single-letter abbreviation of their target amino acid (below). (K) Example tRNA secondary structure validation.

For chromosome-scale contiguity, we generated and assembled long-read and Hi-C data into a new genome assembly and associated gene set. Here, we report on this high-quality resource and technical observations arising, including on telomeric repeats, accurate detection of tandem paralogues, and mitochondrial genome recovery. We also present effective, gene-family-aware annotation that integrates read evidence, computationally-generated automatic predictions, and manual curation to maximize quality as well as continuity with the previous OGS, given its active use by the research community.

## RESULTS and DISCUSSION

### A highly contiguous new genome assembly, including telomeric repeats

The new *O. fasciatus* assembly ihOncFasc1.1 is highly contiguous, anchored to 23 genomic scaffolds (22 nuclear and 1 mitochondrial; Table 1). Nine large scaffolds comprise 99.54% of the assembly (Fig. 1C-D) and contain 99.95% of gene models. These are likely the seven autosomes and XY sex chromosomes identified by karyotype [18, 19]. At 958 Mb, the new assembly is only 3% larger than flow cytometry estimates [5]. We identify the X chromosome based on linkage for the gene *vermilion* (*v*) [20], while high repeat content and smaller size support identification of the Y chromosome [21]. The putative sex chromosomes also have distinct inter-molecular contact patterns from the autosomes (Fig. 1D: few contacts for X, repeat-dominated similarity for Y).

**Table 1.** Genome assembly and annotation summary statistics for the previous and updated assemblies.

| Genome |  |  | Previous Assembly | Updated Assembly |
|---|---|---|---|---|
| Scaffold Number |  |  | 17,224 | 23 |
| Contig Number |  |  | 323,319 | 359 |
| Assembly Length |  |  | 1,099 Mb | 958 Mb |
| Scaffold L/N50 |  |  | 945/340.0 kb | 4/114.0 Mb |
| Contig L/N50 |  |  | 56,195/4.1 kb | 52/5.4 Mb |
| Max Scaffold Length |  |  | 2.2 Mb | 140.9 Mb |
| % Scaffolds > 50 kb |  |  | 88.8 | 100.0 |
| % GC |  |  | 32.6 | 32.1 |
| % Repeat |  |  | 58.0 | 51.5 |
| BUSCO (Benchmarking Universal Single-Copy Orthologues) |  |  |  |  |
|  | Complete | Total | 83.8% | 96.1% |
|  | Complete | Single Copy | 82.9% | 94.8% |
|  | Complete | Duplicated | 0.9% | 1.2% |
|  | Fragmented |  | 6.6% | 3.1% |
|  | Missing |  | 9.6% | 0.9% |
| Annotation |  |  | Previous Annotation | Updated Annotation |
| Total Isoforms/Genes |  |  | 19,811/19,629 | 23,773/15,295 |
| Manually Curated Isoforms/Genes |  |  | 1,697/1,518 | 2,565/1,699 |
| Protein Coding Genes |  |  | 19,614 | 12,451 |
|  | Isoforms - Total |  | 19,793 | 20,832 |
|  | mRNA Isoforms with UTRs 5'/3' |  | 9,768/6,747 | 18,810/19,141 |
|  | Mean mRNA gene length (bp) |  | 13,286 | 52,686 |
|  | Mean Exon/mRNA |  | 5.3 | 9.7 |
|  | Mean Isoforms/Gene |  | 1 | 1.6 |
| Pseudogenes |  |  | 13 | 439 |
| Non-Coding RNA Genes |  |  | 2 | 2,405 |
|  | lncRNA |  | -- | 996 |
|  | miRNA |  | -- | 1 |
|  | rRNA (nuclear/mitochondrial) |  | 2/0 | 278/2 |
|  | snRNA |  | -- | 210 |
|  | snoRNA |  | -- | 45 |
|  | tRNAs (nuclear/mitochondrial) |  | -- | 797/22 |
|  | transcript |  | -- | 54 |
| BUSCO - Longest Isoform Proteome |  |  |  |  |
|  | Complete | Total | 52.1% | 98.3% |
|  | Complete | Single Copy | 50.9% | 97.3% |
|  | Complete | Duplicated | 1.2% | 1.0% |
|  | Fragmented |  | 26.5% | 0.7% |
|  | Missing |  | 21.5% | 1.0% |

Supporting chromosomal pseudomolecule completeness, we identified telomeric repeat content, represented in *O. fasciatus* by the recently characterized hemipteran-specific variant T(T)GGT(T)AGGGA [22]. An average of 207 repeats occur at higher relative density, within regions with generally low complexity, near scaffold termini at one or both ends of the nine largest scaffolds (Fig. 1C, Supplementary Table S1). Scaffold 10, with 254 telomeric repeats at one terminus, potentially comprises a chromosomal arm that failed to fully assemble.

Although genomic DNA (gDNA) derives from whole-body tissue, including the abdomen, contamination screening supported a clean final assembly while providing holobiont bycatch information in the raw data (see Methods, Supplementary Table S2).

### Improved gene set quality while retaining continuity

To assess gene repertoire completeness, we first conducted a hemipteran-specific BUSCO analysis: both the assembly and gene set are >96% complete, of which only 1% is duplicated, with <1% of expected genes missing (Fig. 1E, Table 1).

Beyond orthologue benchmarking, a key goal was to ensure continuity with the previous OGSv1.2, which was characterized by extensive manual curation and use of empirical data for dozens of gene classes [5]. As a result of our multi-pronged strategy (see Methods), >75% of OGSv1.2 genes retain representation in OGSv2.0, even though the total gene count reduced by 22% (Fig. 1F, Table 1). Retention of the manually curated OGSv1.2 fraction is even higher, at 89%. All retained genes, even when modified in new gene models, have meta-data attributes with their former identifiers (OFASxxxxxx), supporting comparisons with previous analyses. Gene models that were not retained largely reflect an improvement in quality, removing fragmented and hypothetical genes that lacked homology. Most curated models that were not retained were known to be incomplete or belonged to gene families with small genes and high evolutionary rates (80% of 168 curated genes not retained; see below on associated annotation challenges).

The lower gene count also represents major increases in gene size (Table 1). A striking feature of hemipteran genomes is their high exon counts, often with three-fold more exons than *Drosophila melanogaster* orthologues, and with a tendency for exons to only be the length of single nucleosomes [5, 23]. Thus, large single genes can serve as a quality metric for assembly and annotation completeness. For example, the OGSv2.0 models for *hemolectin* (*hml*) and *furry* (*fry*), which encode large multi-domain proteins, now include previously missing internal exons and bring together previous partial models in single-model loci of 164- to 389-kb with up to 70 exons (Fig. 1D). Large genes that were not previously curated each subsume 5-13 previous OGS models, such as *sallimus* (*sls*) and *dumpy* (*dpy*), each with ≥170 exons encoding proteins of >18,000 aa (Fig. 1D,G).

Of the 15,258 nuclear genes in the new OGSv2.0, 71% are linked to gene models in the former OGS and 77% are named following orthology conventions or for protein functional descriptors, reflecting annotation quality and fostering their findability and utility in public databases. Additionally, functional annotation led to Gene Ontology assignments for 75% and pathway assignments for 35% of OGSv2.0 (Supplementary Notes S1-S2, [24, 25], [26]). A notable gain compared to the previous OGS is for >2,800 non-protein-coding genes, including pseudogenes and diverse RNA genes (Table 1).

### Gene-family-specific annotation accuracy

Despite substantial improvement in gene lengths and completeness (Table 1; Fig. 1C), annotation accuracy can be highly gene-family-specific. Without prior OGS or manual curation effort, many genes are sufficiently accurately predicted, ranging from tRNAs and histones (see below) to exceptionally large, multi-exonic genes (Fig. 1G). In contrast, genes that are lineage-specific and rapidly evolving, including propensities for pseudogenization or diversification via both tandem duplication and isoform proliferation, remain problematic.

Based on manual curation, these issues affect gene families such as the cytochrome P450s, C2H2 zinc finger transcription factors, odorant receptors, and structural cuticular proteins. On balance, overlooked or inaccurate automatic predictions are compensated by gains in new automatic predictions, but with scope for future improvements in gene structure accuracy and gene family size (Supplementary Notes S3-S4).

Some gene families fare particularly poorly in automatic predictions, including those important for insect physiology and environmental sensing, with implications for immune compound discovery and biodiversity management in the face of climate change [27, 28]. For antimicrobial peptides (AMPs), although EGAPx automatic predictions doubled the number of documented *hemiptericin* genes compared to the previous OGS, 73% of *defensin* genes were not predicted (Fig. 1H). Among chemoreceptors (Supplementary Note S4), comprehensive re-curation of the ionotropic and gustatory receptors (IRs and GRs) reveals the benefit of manual curation for repertoire recovery (Fig. 1H; [27]). In a slight expansion of GRs from the previous OGS [5], we identify at least 182 isoforms for 112 distinct genes, with nearly half of these occurring on chromosome 1 (Fig. 1D), but only 7% were reliably predicted.

### Isoform management and tandem paralogue discovery

Isoform yields reflect active curation alongside evidence from public and new gonad-specific long-read RNA-seq datasets, resulting in a moderate gain in isoforms per gene (Table 1; *cf*., [29]). Initial EGAPx annotation produced many theoretical isoforms with bleed-through: incorrectly linking all exons of alternate isoforms or fusing neighboring genes, with overlapping UTR predictions that lacked intron-spanning read support. Noise in large volumes of expression data may disproportionately impair predictions for lower-orthology gene termini and between regions with highly similar exons. To address this, we performed an expression-filtering step (see Methods). The resulting annotation set had >35% fewer isoforms without loss of unique genes, providing the backbone for OGSv2.0. Known alternative isoforms were recovered for *chitin synthase, nanos*, and *broad* [5, 7], but only after manual curation: EGAPx only predicted a single isoform (even before filtering) or predicted wrong gene structures for additional isoforms. Future, additional long-read RNA-seq data may further improve the *O. fasciatus* isoform repertoire.

In contrast, EGAPx annotation produced an unexpected gain: detection of tandem paralogues with near-identical gene structures and high sequence similarity (97.7-100% coding sequence nucleotide identity). This likely reflects recent gene births that were conflated as single-gene loci in the previous assembly. Overall coverage and individual high-accuracy long reads support these tandem occurrences (*e*.*g*., Fig. 1I). We particularly noticed this phenomenon for cytochrome P450s, catabolic enzymes, and surprisingly for seven copies of the splicing factor *nucampholin*, for which duplication has been associated with evolutionary neofunctionalization [30].

### Syntenic gene linkages and substantial gene clusters

Supporting assembly contiguity, we recovered clustered loci for expected gene families (Fig. 1D, Supplementary Note S3). A 414-kb region on chromosome 5 is the primary histone gene cluster [31], with 22 complete or partial repeats of the syntenic quintet H1-H4-H2B-H2A-H3. Similarly, two regions on chromosome 6 contain tandem arrays of *heat shock 70* (*hsp70*) genes, curiously with interleaved copies of *5S rRNA* genes on the reverse strand, among other *hsp70* cognates. As *hsp70* copy number has been correlated with thermotolerance, it is intriguing that *O. fasciatus* may have 2-3× more *hsp70* genes than dipteran species [32, 33]. For structural cuticle genes, a five-gene cluster in the previous assembly is now an augmented 1.3-Mb locus containing 36 cuticle genes and the same three neighboring genes. Among the AMPs, all 11 *hemiptericin* genes occur in a compact 62-kb locus. Multiple clusters of ORs include about 15 OR genes and often contain linked GR genes.

Our comprehensive analyses of the transcription factor repertoire (Supplementary Note S5) included characterization of the Hox cluster responsible for conserved body patterning across the Bilateria, which is expected to occur as a single, linear cluster in Hemiptera and most insects [11]. All ten Hox genes are present, with >99% nucleotide identity with previous work [5, 9], and with inclusion of the syntenic *miR-10*. However, Hi-C evidence placed the Hox genes in three disparate regions on chromosome 2. Although *Hox2-4* (*pb, zen, Dfd*, and *miR-10*) and *Hox5-10* (*Scr, ftz, Antp, Ubx, abd-A, Abd-B*) are respectively linked, *Hox1* (*lab*) occurs on the opposite strand within a large (15.65 Mb) intervening region (Supplementary Fig. S4). We retained this configuration due to the Hi-C evidence but caution that intra-chromosomal contacts in our adult male gDNA require independent verification of Hox cluster structure.

Additional evolutionarily conserved linkages for developmental regulatory genes [5] were obtained for the Iro-C and *runt*/RD complexes, and paralogous pairs *engrailed-invected* and *wg-wnt10*.

### Repechage of the complete mitochondrial genome in the long-read sequencing era

The circular mitochondrial genome was recovered as a single contig of 17,750 bp, with a 3.3-kb control region and all 37 genes in syntenic order (Fig 1J, [34, 35]). However, size selection for high molecular weight DNA to support nuclear genome assembly, with a median insert size of 16-kb, led to markedly low coverage for the 17.8-kb mitochondrial genome (effective coverage after quality filtering of 2.9x, *cf*. 90.4x for the nuclear genome). Nine genes required manual curation, of which five also required 1-nt assembly-level indel correction. We therefore curated all mitochondrial genes, including verifying: translations for the 13 protein-coding genes, orthology alignments for the *12S* and *16S* rRNAs, and secondary structure and anticodon sequences of the 22 tRNAs (Fig 1K, Supplementary Table S9, Fig. S5, [34, 36]).

Overall, the quality and documentation rigor of this new *O. fasciatus* assembly and OGS provide a valuable resource. Our technical observations at the nexus of next-generation sequencing and lineage-specific molecular features (hemipteran exon richness, gene family evolutionary processes) should support ongoing insect genomics work.

## MATERIALS and METHODS

### Source material

As for the draft genome assembly [5], supported by type specimen deposition, laboratory-cultured *O. fasciatus* (Carolina Biological Supply strain) were used. Bugs were raised under standard conditions (16:8 hour light:dark cycle at 26°C with *ad libitum* organic sunflower seeds, water, and cotton wool for ovipositing).

### DNA/RNA extraction, PacBio HiFi and Kinnex sequencing, Hi-C sequencing

Whole-body gDNA was extracted from a single adult male (manual homogenization in 0.5% SDS lysis buffer, phenol-chloroform extraction, isopropanol precipitation). Hi-C material was prepared as in [37]. Briefly, gDNA was homogenized, formaldehyde-crosslinked, digested with DdeI and DpnII, enrichment-captured with biotin-labelled dATP, SPRI size-selected, and sonic-sheared for 400-450-bp fragments. Total RNA (ovaries, testes, female whole-body tissue) was extracted from single individuals with a Qiagen RNeasy Plus Mini kit (Cat.#74314), with manual homogenization. All extraction yields were confirmed with Qubit fluorometry.

Sequencing libraries were constructed with template-specific kits: PacBio Revio SPRQ High-Fidelity Prep Kit (Cat.#103-522-600) for gDNA, PacBio Kinnex Full-Length RNA Kit (Cat.#103-072-000) with poly(A) selection for RNA, and NEBNext Ultra II DNA Library Prep Kit (Cat.#E7645S) for Hi-C. PacBio sequencing was performed at Maryland Genomics (Baltimore, MD, USA), using a PacBio Revio SMRT Cell with a 24h-run. The Hi-C library was sequenced on an Illumina NovaSeq 6000 system. All library synthesis and sequencing followed manufacturers’ instructions.

### Genome assembly and assessment

Unless otherwise noted, programs used default parameters and published guidelines (Supplementary Table S3).

Raw PacBio HiFi genomic reads were trimmed for adapters with HiFiAdapterFilt [38]. Hifiasm (--dual-scaf; v0.24.0; [39]) was used for the initial assembly, which was 99.67% k-mer complete (Merqury, v1.3; [40]). Resulting contigs were decontaminated with BlobTools (v1.1; [41]: retaining only contigs assigned to Arthropoda or “no-hit”). Duplicated contigs were purged with purge_dups (v1.2.5; [42]). The mitochondrial contig was identified and removed (see below). Hi-C reads were assessed and adapter-trimmed with cutadapt (v4.9; [43]). These were mapped using BWA (v0.7.18; [44]) and deduplicated with Picard (v3.2.0; https://broadinstitute.github.io/picard/), after which YaHS (v1.2.2; [45]) was used for scaffolding. This assembly was inspected in Juicebox (v1.11.08; [46]), resulting in one manual edit to split a scaffold due to a conspicuous, sharp drop in contacts. The final assembly was re-assessed for contamination with NCBI’s FCS-GX tool (v0.5.5). Repeat content was quantified through the EGAPx annotation pipeline (Table 1, see below), with RepeatModeler (v2.0.4) outputs used in QC-assessment of selected loci.

Each step of genome assembly was assessed for gene complement completeness with BUSCO (v5.8.3; [47]) using the OrthoDB dataset hemiptera_odb12 [48]. Additionally, three loci served as manual checks due to their high exon-count gene structures or strong syntenic conservation: *furry, hemolectin*, and the Hox cluster. As noted in the results, the sex chromosomes were identified by gene linkage, size, and repeat profile. Telomeric repeats were identified using the Telomere Identification Toolkit (tidk, v0.2.7; [22]).

### Nuclear and mitochondrial gene annotation

EGAPx (v0.5.0, https://github.com/ncbi/egapx; enabling tRNAscan, CMsearch, and ProSplign;) was used to produce gene annotations for the nuclear genome. As expression evidence input, 100 adapter-screened *O. fasciatus* RNA-seq datasets from NCBI and the three PacBio Kinnex RNA-seq libraries generated here were used. In addition to the built-in EGAPx proteome, previous OGS v1.2 manually curated proteins were used. To minimize bleed-through of the initial EGAPx gene models (see Results), for genes with more than one isoform only models with TPM >1 were retained. Draft computational annotations were also generated with BRAKER (v3.0.8) and StringTie (v3.0.0; mixed-reads mode). The mitochondrial genome was annotated with MitoHiFi (v3.2.2; taxid: 7536 [49]).

Visual inspection and manual curation were performed on >2,500 nuclear and all mitochondrial gene models, using the i5k Workspace@NAL [50] Apollo interface. Evidence tracks for RNA-seq and all annotation sets (EGAPx with and without filtering, StringTie, BRAKER, OGSv1.2) were considered. Additionally, orthologous sequence alignments, phylogenetic trees, and NCBI BLAST results supported gene structure construction and validation. EGAPx produced gene models most consistent with RNA-seq and protein evidence, especially for large genes that were often broken into multiple models in other annotation sets (*e*.*g*., Fig. 1G). EGAPx also out-performed BRAKER and StringTie for BUSCO metrics. Nonetheless, curated gene models were generated for erroneous or absent EGAPx predictions (*e*.*g*., Fig. 1H). The final OGSv2.0 was compiled as a merge of the filtered EGAPx, MitoHiFi, and curated models, enhanced with functional annotation assignments (Supplementary Notes S1-S2, [26]).

See also the Supplementary Materials PDF and Excel files (methods, tables, figures, notes).

## STATEMENTS and DECLARATIONS

## Acknowledgments

We thank Ariel Bar Lev for the suggestion and support to include Orthologer for gene naming. The milkweed bug photograph (Fig. 1) was taken at Avalon Park and Preserve, Stony Brook, NY, USA, courtesy of Deniz Erezyilmaz, used with permission.

## Author Contributions

Biological sample preparation: E.C.M., K.R., L.P., A.J.M. Biological sample transport/ shipment: E.C.M., K.R., L.P. Biological sample processing: C.B.C., S.B.S., S.M.G., R.L.C., A.N.K. DNA sequencing: S.B.S., S.M.G., R.L.C., A.N.K. Genome assembly: C.B.C. Genome browser and blast setup: M.F.P., A.M.C. Manual annotation: I.V.F., N.P., K.A.P. Gene set analysis: I.V.F., A.D.C., K.A.P. OGS generation: C.B.C., M.F.P. OGS processing: M.F.P., K.A.P. Data management: C.B.C., M.F.P., S.B.S., S.M.G., K.A.P. Functional annotation analysis: A.M.C, K.A.P., M.F.P., R.J.S. Data analysis and visualization: C.B.C., K.A.P. Primary paper writing: C.B.C., M.F.P., K.A.P. Project funding: C.B.C., A.M.C., L.P., A.J.M., A.M.S., K.A.P. Project management: C.B.C., M.F.P., A.K.C., K.A.P. All authors approved the manuscript.

## Funding and declarations

This work was supported by: the U.S. Department of Agriculture (USDA) -Agricultural Research Service (ARS), Agreement No. 59-6080-5-001 “Managing Whiteflies and Whitefly-transmitted Viruses in Vegetable Crops in the Southeastern U.S.” to C.B.C, A.J.M, and A.M.S.; USDA-ARS, Agreement No. 58-8260-4-003 to A.M.C.; National Institutes of Health, grant R01GM113230 to L.P.; German Research Foundation, *Deutsche Forschungsgemeinschaft*, project PA 2044/2-1, within the consortium SPP 2349 *GEvol*, “The Genomic Basis of Evolutionary Innovations”, to K.A.P. This research used sequencing resources supported by 2040-30400-003-000-D “Expanding Molecular Pest Management in Tropical Fruit Flies and Other Invasive Species” to S.B.S., S.M.G., R.L.C., and A.N.K., as well as resources provided by the SCINet project of the USDA-ARS Project 0500-00093-001-00-D.

Any opinions, findings, conclusions, or recommendations expressed in this publication are those of the author(s) and do not necessarily reflect the policies and views of the U.S. Department of Agriculture. Mention of trade names or commercial products in this publication is solely for the purpose of providing specific information and does not imply recommendation or endorsement by the USDA. The USDA is an equal opportunity provider and employer.

## Conflict of Interest

The authors declare no conflict of interest.

## Data availability

Genomic data is available at the National Center for Biotechnology Information (NCBI) under BioProject accession number PRJNA1444127, and associated sequence read archive (SRA) and genome records. The Official Gene Set and associated functional annotations are also available at the Ag Data Commons (provisional URL: [26]). The genome assembly and annotations can be viewed at the i5k Workspace@NAL (https://i5k.nal.usda.gov/, [50]).

## Notes

### Competing Interest Statement

The authors have declared no competing interest.

