## Supplemental File 1 for "Chromosome-level genome assembly and new official gene set for the milkweed bug *Oncopeltus fasciatus*, an eco-evo-devo research model"

#### Supplementary Materials:

##### In this PDF:

<u>Raw data and assembly documentation</u>:

Table S1. Telomeric repeat densities at scaffold termini.

Table S2. Raw and processed genome assembly metrics, including for holobiont bycatch sequence data.

<u>Methods documentation</u>:

Table S3. Documentation of bioinformatics tools used.

Note S1. Official Gene Set generation methods documentation.

Note S2. Functional annotation methods documentation.

Table S4. Functionally annotated fraction of the OGS.

<u>Results documentation</u>:

Note S3. Clustered gene families.

Table S5. Repertoires of selected clustered gene families.

Note S4. Chemoreceptor repertoires: nomenclature, identification strategies, family sizes.

Table S6. Chemoreceptor counts per family in the previous and current OGS datasets.

Figure S1. Phylogenetic assessment of candidate IRs identified computationally.

Figure S2. EGAPx performance on all classes of curated chemoreceptor models.

Table S7. Odorant receptor protein functional annotation profile.

Table S8. Odorant receptor family size extrapolation by all search strategies.

Note S5. Transcription factor repertoire.

Figure S3. Transcription factor family sizes in the previous and new OGS.

Figure S4. Hox cluster assembly evidence.

Table S9. Translation code for mitochondrial tRNAs.

Figure S5. Sequence alignments for the mitochondrial rRNA genes.

##### In a separate Excel file:

Supplementary Data File 1. Complete list of 710 transcription factor genes, including family assignment, FlyBase homologue ID, method of identification in the genome, nature of gene model editing, and alias ID for equivalent gene model in the previous OGSv1.2.

**Table S1. Telomeric repeat densities at scaffold termini.** Regions with a relatively high-density occurrence of the hemipteran telomeric repeat motif TTGGTAGGGA were identified near the termini of the chromosomal pseudomolecules for the autosomes and sex chromosomes [1]: exact scaffold coordinates and repeat count are reported here.

| Chromosome ID | 5′ terminus region | 5′ # repeats | 3′ terminus region | 3′ # repeats |
| --- | --- | --- | --- | --- |
| Chromosome 1 | 0 - 10,000 | 107 | 140,940,000 - end | 347 |
| Chromosome 2 | 0 - 10,000 | 149 | 122,940,000 - end | 249 |
| Chromosome 3 | 0 - 10,000 | 279 | 110,560,000 - end | 217 |
| Chromosome 4 | 0 - 10,000 | 170 | 113,960,000 - end | 194 |
| Chromosome 5 | -- | -- | 111,610,000 - end | 338 |
| Chromosome 6 | 0 - 10,000 | 98 | 102,950,000 - end | 138 |
| Chromosome 7 | 0 - 10,000 | 238 | -- | -- |
| Chromosome X | 0 - 10,000 | 221 | 107,710,000 - end | 207 |
| Chromosome Y | -- | -- | 40,400,000 - end | 159 |

**Table S2. Raw and processed genome assembly metrics.** Metrics document modest holobiont bycatch sequence data and no complete or near-complete bacterial genomes, as assayed by BlobTools [2] and for prokaryotic BUSCO [3, 4]. After generating the draft annotation, we manually removed small scaffolds (<30 kb) that lacked gene models and contained high repeat content.

| | | | |
|---|---|---:|---:|
| **Sequencing Metrics:** | | | |
| PacBio HiFi Read Number | | | 5,931,082 |
| PacBio HiFi Read Length (bp) | | | 94,294,574,450 |
| N50 read length/ median insert size (kb) | | | 16.04 |
| Heterozygosity % from Kmer analysis | | | 1.29 |
| % Reads Mapping to assembly | | | 99.71 |
| Mean read coverage | | | |
| | nuclear | | 90.4 |
| | mitochondria | | 2.9 |
| BUSCO - bacteria_odb12 (% complete) | | | 25.9 |
| **Decontamination Metrics** (contig count and length (Mb)): | | | |
| Total sequence volume | | 160 | 22.75 |
| | Euglenozoa | 155 | 22.31 |
| | Chordata | 2 | 0.31 |
| | Bacillota | 2 | 0.08 |
| | Pseudomonadota | 1 | 0.05 |
| **Haplotype Purging** (contig count and length (Mb)): | | | |
| Total sequence volume | | 109 | 64.33 |
| **Manual Purge Metrics - Post Draft Annotation** (contig count and length (kb)): | | | |
| Total sequence volume | | 9 | 113.88 |
| **Final Assembly Supplementary Metrics:** | | | |
| % Gaps | | | <0.00 |

### Table S3. Documentation of bioinformatics tools used (see also main text Methods).

| Tool | Version | Reference |
| --- | --- | --- |
| AGAT | 01.07.00 | [5] |
| AgBase functional annotation pipeline | 2026 | [6, 7] |
| blobtools | 1.1 | [2] |
| BRAKER | 3.0.8 | [8] |
| BUSCO | 05.08.03 | [3] |
| BWA | 0.7.18 | [9] |
| ClipKIT alignment trimming | 02.11.04 | [10] |
| Cutadapt | 4.9 | [11] |
| EGAPx | 0.5.0 | [12] |
| EMBOSS | 6.6.0 | [13] |
| FastTree phylogeny | 02.02.00 | [14] |
| FCS-GX tool | 0.5.5 | [15] |
| FlyBase pathway | 2024 | [16] |
| Gene Ontology (GO) | 2026 | [17] |
| GitHub Copilot | GPT-5.3-Codex (2026) | Open AI, https://chatgpt.com/codex/ |
| GFF3toolkit | 02.01.00 | [18] |
| HiFiAdapterFilt | 3.0.0 | [19] |
| Hifiasm | 0.24.0 | [20] |
| HISAT2 | 2.1.0, 2.2.1 | [21] |
| i5k Workspace@NAL, Apollo | 02.08.01 | [22, 23] |
| Integrative Genomics Viewer (IGV) | 2.19.2 | [24] |
| InterPro | 110.0 | [25] |
| IQ-TREE phylogeny | 02.04.00 | [26] |
| Juicebox | 01.11.08 | [27] |
| KEGG | 2025 | [28] |
| MAFFT alignment | 7.526 | [29] |
| Merquery | 1.3 | [30] |
| MitoHiFi | 03.02.02 | [31] |
| MOTIF search | Last accessed 29 Nov. 2026 | [32] |
| MUSCLE alignment | 5.3 | [33] |
| OrthoDB | hemiptera_odb12, bacteria_odb12 | [4] |
| Orthologer | 03.08.00 | [4] |
| Phlogeny.fr pipeline | 2 | [34] |
| Picard | 03.02.00 | broadinstitute.github.io/picard |
| purge_dups | 01.02.05 | [35] |
| R2DT RNA secondary structure | 2 | [36, 37] |
| RAxML-NG phylogeny | 2.0.0 | [38] |
| Reactome pathway | 2024 | [39] |
| RepeatModeler | 2.0.4 | [40] |
| RNAfold WebServer, ViennaRNA Package | 2 | [41, 42] |
| StringTie | 3.0.0 | [43] |
| Telomere Identification Toolkit (tidk) | 0.2.7 | [1] |
| YaHS | 01.02.02 | [44] |

**Note S1. Official Gene Set generation methods documentation**.

The Official Gene Set (OGS) v2.0 is a composite of manually curated annotations and filtered EGAPx gene predictions. We established two private Apollo v2.8.1 [23] browsers at the i5k Workspace@NAL [22] for the nuclear and mitochondrial genomes, respectively. Evidence tracks to support manual annotation included RNA-Seq mapped via HISAT2 v2.1.0 [21] (accessions SRR24224604, SRR24224610, SRR24224594, SRR24224641, SRR30963625, SRR24224621, SRR30963628, SRR24224636, SRR24224634, SRR24224618), OGSv1.2 annotations [45] mapped to the new genome assembly, as well as predictions from EGAPx v0.5.0 [12] (pre- and post-filtered), StringTie v3.0.0 [43], BRAKER v3.0.8 [8], and MitoHiFi v3.2.2 [31]. We performed extensive cleanup of the annotation metadata, both manually and programmatically, to conform with community nomenclature [46] and GFF3 standards [47, 48], as well as NCBI submission guidelines [49], using a variety of custom Perl scripts (provisional URL: [50]), AGAT v1.7.0 [5], and the GFF3toolkit v2.1.0 [18].

We enhanced functional annotations of the filtered EGAPx annotations as follows. First, for isoforms within a gene model with divergent functional descriptions, the most abundant description was propagated across all isoforms (or, if tied, the description to propagate was chosen at random). Product descriptions for 343 mRNAs and 54 transcripts were updated in this way. Second, descriptions that matched “uncharacterized protein” were replaced by informative (*i.e*., not “hypothetical protein”, ‘uncharacterized protein”, or “protein of unknown function”) functional descriptions from Orthologer v3.8.0 [4]; this process provided updated annotations for 1,545 mRNAs and 69 transcripts.

Manual annotations were merged with the filtered EGAPx and MitoFinder annotations, with manual annotations superseding all overlapping models, using the GFF3toolkit v2.1.0 gff3_merge program. We linked models from the merged dataset to the previous OGSv1.2 to establish continuity between the datasets. We merged OGSv1.2 and the new OGSv2.0 using the gff3_merge program to identify best matches between the two datasets, which were augmented by manually provided matches to >215 gene models, resulting in final ‘Alias’ assignments for 10,793 genes. We assigned new identifiers using the gff3_ID_generator.py tool from the GFF3toolkit, which were also propagated as locus tags. Protein, coding sequence, and transcript fasta files were created using the GFF3toolkit gff3_to_fasta function (nuclear genome) and the EMBOSS Transeq tool (mitochondrial genome, [13]). The OGSv2.0 is archived at the NCBI, and is available under BioProject number PRJNA1444127, as well as the i5k Workspace@NAL (https://i5k.nal.usda.gov/data-downloads).

Custom scripts to create OGSv2.0 are available at the Ag Data Commons (provisional URL: [50]), and were either written by MFP, or created with GitHub Copilot using model GPT-5.3-Codex (Open AI, https://chatgpt.com/codex/, last accessed 18 November 2026).

### Note S2. Functional annotation methods documentation.

We enhanced functional annotations of the new OGSv2.0 with Gene Ontology (GO) [17, 51], KEGG [28], Reactome pathway [39], and FlyBase pathway [16] assignments, using the AgBase functional annotation pipeline [6, 7]. For KEGG assignments, the fellow true bug (Heteroptera) *Cimex lectularius* was selected as the reference species. We also applied the pipeline to OGSv1.2 to ask whether GO and pathway annotations improved in the new dataset. 14,876 and 6,831 OGSv2.0 proteins had GO and pathway annotations, respectively, compared with 11,238 and 3,552 OGSv1.2 proteins, an 18.6% increase for GO and 16.7% increase for pathway annotations (Table S4). As the fraction of protein-coding genes with functional annotation attributes is higher in the OGSv2.0 despite an overall 22% reduction in total gene count compared to the OGSv1.2, this improvement is likely due to having more complete gene models in OGSv2.0, in which key functional domain complements are also more complete and more readily recognized. Functional annotations are archived at the Ag Data Commons (provisional URL: [50]) and available at the i5k Workspace@NAL (https://i5k.nal.usda.gov/data-downloads).

**Table S4. Functionally annotated fraction of the OGS.** Counts and percentages of Gene Ontology and pathway annotations for OGSv1.2 and OGSv2.0 proteins and genes.

| | OGSv1.2 | | OGSv2.0 | |
|---|---|---|---|---|
| | **Proteins** | **Protein-coding Genes** | **Proteins** | **Protein-coding Genes** |
| **GO Biological Process** | 8,599 (43.44%) | 8,471 (43.19%) | 11,460 (58.09%) | 7,072 (56.80%) |
| **GO Molecular Function** | 8,793 (44.42%) | 8,698 (44.35%) | 11,624 (58.92%) | 7,192 (57.77%) |
| **GO Cellular Component** | 8,330 (42.09%) | 8,213 (41.87%) | 11,249 (57.02%) | 7,050 (56.63%) |
| **Any GO annotation** | 11,238 (56.78%) | 11,091 (56.55%) | 14,876 (75.41%) | 9,246 (74.27%) |
| **FlyBase pathways** | 1,080 (5.46%) | 1,060 (5.40%) | 1,623 (8.23%) | 915 (7.35%) |
| **Reactome pathways** | 732 (3.70%) | 720 (3.67%) | 1,179 (5.98%) | 664 (5.33%) |
| **KEGG reference pathways** | 2,939 (14.85%) | 2,909 (14.83%) | 6,200 (31.43%) | 3,787 (30.42%) |
| **KEGG species (*Cimex lectularius*) pathways** | 2,515 (12.71%) | 2,488 (12.68%) | 5,181 (26.26%) | 3,158 (25.36%) |
| **Any pathway annotation** | 3,552 (17.95%) | 3,509 (17.89%) | 6,834 (34.64%) | 4,138 (33.23%) |

#### Note S3. Clustered gene families.

Gene families that are prone to lineage-specific expansion and that often occur in tandem clusters can be a challenge for accurate automatic gene model prediction, even while long-read gDNA assembly provides a better framework for their identification. Single-exon genes such as histones, *hsp70*, and *5S rRNA* were well predicted and can serve as validation of assembly contiguity. However, cuticle structural protein, cytochrome P450, and (C2H2) zinc finger transcription factor genes, as multi-exon genes often occurring in tandem clusters, were more prone to bleed-through, chimeric fusion of neighboring genes and omissions. In going beyond protein-coding sequence information or a focus on BUSCO metrics and single-copy orthologues, here we provide further details on copy number, genomic organization and cluster structure, and comparisons with other species for these gene families (Table S5).

##### Histones

Of 112 total histone genes, 104 occur in a single cluster on chromosome 5, all with the same transcriptional orientation. The quintet syntenic repeat of H1-H4-H2B-H2A-H3 is complete except for the three 5′-terminal and final 3′-terminal clusters being comprised of 3-4 genes. In 15 of the 22 clusters, histone H3 is predicted to be a pseudogene. There are few individual histone genes elsewhere in the assembly (all of which were manually annotated: six protein-coding genes of the classes H2A, H2B, and H3, and perhaps a small handful of pseudogenes). Most histone genes outside of the cluster have divergent, multi-exonic structures and in some cases multiple isoforms, whereas within the cluster only some H1 copies are multi-exonic.

**Table S5. Repertoires of selected clustered gene families.** Gene counts per family are specified for the total estimated count and the manually curated fraction, as indicated. Counts were derived from review of gene name/ description for automatic predictions (see Note S1), or further analysis of transcription factors (see Note S5). For clarity, isoform counts are omitted for the zinc finger proteins; P450s are the only other family with a notable number of isoforms; see Note text for further details.

| Gene family | OGSv1.2 curated count | OGSv2.0 count:<br>all / curated | Clustered distribution notes |
| --- | --- | --- | --- |
| Histone<br>(H1, H2A, H2B, H3, H4) | 11 | 112 / 15<br>(all models visually inspected) | Single primary cluster: 104 genes in partial or complete tandem quintets, within 414-kb locus |
| Heat shock protein 70 (*hsp70*) | 7 | 28 / 23 | Two adjacent clusters, each interleaved with *5S rRNA* genes on the other DNA strand:<br>4 *hsp70* genes within a 32.9-kb locus,<br>16 *hsp70* genes within a 111.2-kb locus.<br>The two loci span 1.0-Mb on chromosome 6. |
| *5S rRNA* | -- | 259 / -- | Interleaved with *hsp70* genes, flanking a 216 gene cluster; 98% of genes in 12.2-Mb locus |
| Cuticle structural protein | 173 | 147 / 111<br>(85% / 64%<br>of originally curated models) | 87 cuticle genes (59%) occur in four large clusters comprised of 7, 8, or 36 (twice) cuticle proteins in loci of 80-kb to 1.1-Mb, with very few non-cuticle genes within the loci |
| Cytochrome P450 | 20 | 81 genes / 43<br>106 isoforms / 48 | 47 P450 genes (58%) occur in small local clusters comprised of 2-5 adjacent genes |
| Zinc finger (ZF) transcription factor (“all”)<br>$C_2H_2$ ZF subfamily | 114 | All: 338 / 198<br><br>C2H2: 290 / 174 | 101 ZF transcription factors genes (30%) occur in small clusters comprised of 2-6 adjacent genes, with one 22-gene cluster for C2H2 ZFs |

#### Heat shock protein repertoire and *hsp70* and *5S rRNA* gene tandem arrays

Of 28 total *hsp70* genes, 20 (71%) highly similar genes occur in two distinct tandem arrays on chromosome 6 (Table S5). The gDNA read data includes individual, high-quality reads covering 8 of the 16 genes in the second cluster (as in main text Fig. 1I), although coverage in the middle of this cluster drops (mean of 39.4x, *cf.* mean of 90.4x for the entire nuclear genome). Thus, the tandem repeats of *hsp70* genes on the forward strand and *5S rRNA* genes on the reverse strand are supported, although the exact copy number awaits further validation.

None of these properties of high sequence similarity among paralogues, high copy number, tandem organization, or linkage with *5S rRNA* genes is observed in the short-read, but reasonably contiguous, genome assemblies of the fellow hemipterans *Cimex lectularius* or *Halyomorpha halys*, which feature few, more diverse, unlinked *hsp70* genes [52, 53].

As for the *5S rRNA* genes, of 259 total genes in the OGSv2.0, all but four reside within a 12.2-Mb region of chromosome 6, with: 4 and 15 genes interleaved in the two respective *hsp70* clusters, a tight tandem array of 216 *5S rRNA* genes in a 466.5-kb locus between the two *hsp70* arrays, and with the remaining 20 *5S rRNA* genes on chromosome 6 also occurring in clusters of 2-6 genes. The total complement and tandem array organization of *5S rRNA* genes are consistent with other insect genomes, with the *O. fasciatus* gene count intermediate to that of *Drosophila melanogaster* and *Tribolium* beetle species [54, 55]. As *5S rRNA* proliferation has been associated with satellite, repetitive DNA [55], an initial lineage-specific linkage of *hsp70* with *5S rRNA* in *O. fasciatus* could underlie the species-specific, recent proliferation of *hsp70* genes that we newly report here.

Whereas none of the 20 tandem *hsp70* genes was documented in the previous OGSv1.2, the 8 other *hsp70* genes, which are scattered elsewhere in the genome and encode more diverse proteins, had been recognized (and were manually curated). Similarly, all 14 other heat shock protein genes of other classes in the OGSv2.0 were all also identified in the previous OGSv1.2 (encoding heat shock proteins of sizes 10, 40, 60, 83, 90, and 110 kDa).

#### Additional clustered gene families: cuticle, P450, and zinc finger transcription factor proteins

The small genes encoding cuticle structural proteins were extensively manually annotated in the previous OGSv1.2, including for protein family assignment (for the families: RR-1, RR-2, CPAP1, CPAP3, TWDL, CPF; [56]). Despite lift-over mapping of previous models, this gene family fared relatively poorly for automatic gene model recognition. Thus, the OGSv2.0 cuticle gene repertoire of 150 transcripts for 147 genes has 13% fewer genes than the previous OGS (Table S5). This is despite current manual curation for 76% of the OGSv2.0 cuticle genes, including re-curation for 54% of the previously annotated set. However, only 110 of the original 173 genes (64%) both successfully mapped to the assembly and coincided with either a manually curated or an automatic gene model; the further 37 cuticle genes in the OGSv2.0 represent new, additional genes. Thus, projected estimates are that a further 60-100 cuticle genes may be present in the genome, particularly for those encoding smaller peptides (80-120 aa). The genes’ small size and extensive clustering seem to account for these challenges. Specifically, 78% of all recognized cuticle genes occur in one of 11 distinct clustered loci. Notably, each of chromosomes 5 and 6 contained a single cluster of 36 cuticle genes, in addition to further, smaller clusters.

Cytochrome P450 genes are known for their important roles in detoxification of xenobiotic compounds and hence for positive selection for diversification to support these functions [57, 58]. In the OGSv2.0, a total of 81 cytochrome P450 genes are fairly evenly distributed across all autosomes (4-19 genes per chromosome), with one additional gene on the X chromosome. Over half (58%) occur in tandem – in pairs or in clusters of up to 4-5 genes – in 16 discrete loci (Table S5). Most of this gene family (74 genes, 91%) was already present in the previous OGSv1.2 and was successfully reincorporated into the new OGSv2.0, but manual curation was necessary to split chimerically fused tandem genes in multiple instances. Also, this repertoire is somewhat small compared to that reported in draft genome assemblies for other paraneopterans including phytophagous *Halyomorpha halys* (141 genes, [53]) and *Frankliniella occidentalis* (112 genes, [59]) or carnivorous *Gerris buenoi* (103 genes, [60]), although larger than that in the obligately hematophagous *Cimex lectularius* (58 protein-coding genes and 1 pseudogene, [52]). Given the phytophagous lifestyle of *O. fasciatus*, further review of the assembly to assess the full scope of the cytochrome P450 repertoire is recommended in future analyses.

In OGSv2.0, 338 zinc-finger-containing genes are classed as transcription factors (TFs, see Note S5, below). Of these, 86% (290 genes) belong to the C2H2 superfamily. With the exception of one tandem pair for each of two other subfamilies (GATA and C4 zinc finger TFs), all clustering of zinc finger TFs in the genome is for the C2H2 subfamily. One-third of all C2H2 zinc finger TFs occur in one of 29 clustered loci, with 2-6 genes per locus for 28 loci as well as a single locus with 22 C2H2 zinc finger TFs on chromosome 2 (Table S5). However, as zinc finger proteins that act as repressive TFs are often under positive selection to increase both the number of tandem zinc finger domains encoded by individual genes and to duplicate these genes in tandem within the genome [56, 61], comprehensive manual curation would be necessary to distinguish potential exon bleed-through (chimeric fusions of adjacent genes) from the actual number of distinct zinc finger TF-encoding genes.

Thus, these gene families with clustered, lineage-specific expansions are moderately well represented in the current OGSv2.0, but with expected increases in gene family size with targeted future analysis and curation. Going forward, new deep-learning gene prediction algorithms (*e.g.*, [62]) that can be trained on existing manually curated models for these challenging gene families may improve accuracy and completeness for their representation here and in other insects’ official gene sets.

### Note S4. Chemoreceptor repertoires: nomenclature, identification strategies, estimated family sizes.

All previously curated chemoreceptors [56] that were explicitly sought in the new assembly by tBLASTn were successfully identified (n=256, 78% of all previously-curated models), with no lost models, as would be expected for a high-quality new genome assembly dataset. Despite extensive expertise and curation for OGSv1.2 [56, 63], the previous characterization of the chemoreceptor repertoire was likely incomplete due to draft assembly fragmentation limitations. Hence, in addition to a high fraction of re-curation, we also queried the final OGSv2.0 to assess the extent to which additional chemoreceptor genes could be identified. We find a modest gain for the gustatory receptors (GRs) and a virtually unchanged family size for the ionotropic receptors (IRs), but with an estimated potential increase of 33% for the odorant receptors (ORs; Table S6).

**Table S6. Chemoreceptor counts per family in the previous and current OGS datasets.** The manually curated and computationally predicted fractions are indicated. The fraction of genes that encodes a single transcript or multiple isoforms, and that is pseudogenic (either a standalone pseudogene or a pseudogenic isoform among protein-coding isoforms of a gene), is indicated as a subset of the total count (no OR pseudogenes were identified). Predicted candidates were identified by three approaches: alias attribute from curated chemoreceptors in OGSv1.2 (if not re-annotated manually), computationally-assigned gene name/ description, and functional annotation attributes (see “Search strategies”, below). These candidates were then manually reviewed for: protein size, mapped OGSv1.2 chemoreceptor gene models, BLASTp hits and recognized conserved domains at GenBank, and by phylogenetic analysis (details below).

| Chemoreceptor family<br>Genes/ Isoforms [§] | OGSv1.2<br>(manual: all) | OGSv2.0<br>(manual) | OGSv2.0<br>(predicted) | OGSv2.0<br>estimated total | OGSv2.0<br>net change |
|---|---|---|---|---|---|
| Gustatory<br>Single-transcript<br>Multi-isoform<br>--<br>Pseudogenic | 115/170 ^<br>81/81<br>34/89<br>--<br>8/10 | 112/182<br>75/75<br>37/107<br>--<br>9/11 | 15/17<br>13/13<br>2/4<br>--<br>N/A | 127/199<br>88/88<br>39/111<br>--<br>9/11 | Confirmed gain:<br>3/9<br>Estimated gain:<br>18/26<br>(+16% / 15%) |
| Odorant<br>Multi-isoform<br>--<br>Missing<br>(known from OGSv1.2)* | 121/122 ^^<br>1/2 | 48/48<br>0/0 | 74/76<br>2/4 | 122/124<br>2/4<br>--<br>39/39<br>Potential total: 161/163 | Confirmed gain:<br>1/2<br><br>Estimated gain:<br>40/41<br>(+33%) |
| Ionotropic<br>--<br>Pseudogenic | 37/37<br>--<br>2/2 | 37/37<br>--<br>0/0 ** | 2-4 / 2-4 | 39-41/39-41 | Gain: 2-4 / 2-4<br>(≈ +8%) |

[§] Only isoforms that encode distinct proteins are included here (not those that differ in UTR sequence only).

^ Previously, 169 of 170 GR isoforms were reported [56], as a second isoform of *Gr7* was inadvertently omitted.

^^ (Re-)curated ORs include definitive ORs as well as the *odorant receptor coreceptor* gene (*OrCo*).

* See text note and Table S8 for details on expected/missing ORs, below.

** See text note for assessment on IR pseudogene status, below.

#### Search strategies for candidate chemoreceptors among computationally predicted models

*(1) Alias search strategy:* A list of all previous manually curated chemoreceptor IDs in OGSv1.2 was used as a query on the summary file of the OGSv2.0 GFF3 to identify all new gene models with an alias attribute (synonym tag) from the previous OGS.

*(2) Name/description search strategy:* A summary file based on the OGSv2.0 GFF3 file was searched for the word “gustatory”, “odorant” or “ionotropic”, in gene name or gene description text field entries, making use of the EGAPx and Orthologer descriptions (see Note S1), as a first-pass search strategy and then assessed further.

*(3) Functional annotation attribute search strategy:* A summary file of all gene ontology (GO) attributes per gene model (see Note S2) was screened for specific GO terms in an iterative fashion. The GO terms were determined based on gene family members that were already re-curated or obtained by the alias and name approaches.

#### GR nomenclature, repertoire retention and gains, and gene/isoform status

The naming/numbering of the GRs conforms to the convention already established in the literature and followed in the previous OGSv1.2 [56], wherein *Gr1-Gr7* encode carbon dioxide receptors, *Gr8-Gr10* encode candidate sugar receptors, *Gr11* encodes a fructose receptor orthologue, and all remaining GRs are more divergent and lineage-specific.

All 170 previously curated GR genes and isoforms in OGSv1.2 could be manually reidentified, aided by successful lift-over mapping onto the new assembly for 159 models (94%), with tBLASTn used to identify the loci of the models that did not map. The original names were retained for the majority of GRs, with a few minor changes. Specifically, manual annotation within the new genome assembly led to six previous, partial individual genes in OGSv1.2 being subsumed as complete models of alternative isoforms for four other previously-identified genes, leading to a slight reduction in gene count and increase in isoform count. In detail, previous *Gr57*, *Gr58*, and *Gr59* are now isoforms 1-3, respectively, of *Gr41*; previous *Gr66* is now *Gr65 isoform 2*, previous *Gr71* is now *Gr70 isoform 7*, and previous *Gr72* is now *Gr73 isoform 1*. As is customary, isoforms were numbered sequentially by declining locus size, with the first isoform occupying the largest genomic locus; thus, whereas GR gene names are retained, isoform gain and reassignment led to adjustment of isoform sequential IDs, accordingly.

In addition, 3 single-transcript genes and 9 additional isoforms of previously-curated GR genes were added to the OGSv2.0. Newly-annotated isoform gains (*cf.*, those that were reassigned to isoform status) include a pseudogenic isoform for *Gr36* and 8 protein-coding isoforms for *Gr82* (this gene was truncated at the end of a scaffold in the previous assembly, impairing recognition of all isoforms, which now total 11). The new genes are identified by the new, unique identifiers *Gr116-Gr118* for clarity (rather than re-using gene numbering for previous genes that have now been subsumed as isoforms). Hence there are a few gaps in an otherwise continuously numbered series *Gr1-Gr118* for the repertoire of 112 GR genes.

#### GR gene structure and model completeness

GR genes are characterized by a large initial exon and three small 3′ protein-coding exons [63], where alternate isoforms share the three 3′ exons while differing for the transcription start site and the first large exon, which encodes ligand-binding specificity [64]. GRs have been a challenge to fully identify in genome assemblies, as their lineage-specific expansions, alternate isoform structure, and limited expression data ([65]: restricted, context-dependent expression in rare cell types) have impaired automatic predictions and hampered evidence for manual reconstruction. Extensive expertise (*e.g.*, [63, 65-67]) and offline manual curation efforts ([56], to overcome draft genome assembly fragmentation limitations) were applied to generate a high-quality GR annotation set in the previous OGSv1.2, but nonetheless 29 GR models were known to be incomplete (17.2% of 170) due to missing small internal or C-terminal coding exons or due to N-terminal truncations. This often affected about 20-50 aa of an expected total protein size of about 365 aa. In the new OGSv2.0, only three models (1.6%) remain incomplete, each lacking one exon of 20-25 aa (*Gr26* and *Gr30* lack the final C-terminal coding exon, *Gr64* lacks the second exon).

#### GR pseudogenes

GR family evolution includes both lineage-specific gains through gene duplication and proliferation of alternative isoforms as well as gene loss through pseudogenization, primarily due to small indel or nucleotide substitution mutations resulting in frameshifts or in-frame stop codons, chiefly affecting the large first exon. In the previous OGSv1.2, 10 pseudogenic transcripts were identified: two pseudogenes each comprised of a single transcript as well as 8 pseudogenic alternative isoforms of 6 GRs that also have intact protein-coding isoforms. In the new OGSv2.0, pseudogenes continue to comprise 6% of all GR transcripts (11 of 182), with only minor changes. Nine previous pseudogenic transcripts remain unchanged, while one previous pseudogenic isoform could be reclassified as protein-coding. At the same time, one previous protein-coding isoform was reclassified as pseudogenic, and one pseudogenic isoform was newly added (as noted above).

#### GR computationally-predicted repechage of additional gene models

In addition to the 3 genes and 9 isoforms gained through manual curation (described above), we also used functional annotation profiles to query the automatically generated gene models in the OGSv2.0, to search for additional GRs. Of the 170 curated, protein-coding GRs, 86.5% received functional annotations, comprised of ten distinct GO terms that co-occurred in three distinct profiles of 2-7 terms per gene. First, the three known sugar receptors, Gr8-Gr10, have the most distinct profile (plasma membrane cellular component, GO:0016020, and three additional terms only shared among the sugar receptors: GO:0007606, GO:0008527, GO:0050912). Second, 85 curated GRs shared 7 GO terms associated with not only the plasma membrane (GO:0016020), as above, but also taste perception (GO:0050909), chemosensory behavior (GO:0007635), male courtship behavior (GO:0008049), and neuron cell components (GO:0030424, GO:0030425, GO:0043025). An additional 6 curated GRs were annotated with five of these terms (omitting the two behavioral, biological process terms). Third, 53 curated GRs were simply annotated for the two GO terms of plasma membrane (GO:0016020) and taste perception (GO:0050909), as above, but no other terms.

These three GO-term profiles all identified additional candidate GRs among the uncurated gene models in the OGS. The sugar receptor profile recovered a single additional candidate (OFAS2_006618) that also conforms to this subfamily for computationally assigned name, albeit with a somewhat divergent sequence compared to Gr8-Gr10. Together, the second and third GO-term profiles recovered an additional 17 candidate GR genes (with a total of 19 isoforms): 3 genes each with the 7-term and 5-term profiles, and 11 further candidates with the 2-term profile. However, five of these were also identified by using name or GO-term search strategies to identify the closely-related ORs (with overlap of at least one gene for each of the 2-, 5-, and 7-term GO profiles). Phylogenetic analysis of the newly identified candidates alongside representative subsets of known, previously-curated GRs (n=35) and ORs (n=23), and optionally with IRs as an outgroup (n=37) suggests that of the five genes identified by both GR and OR search strategies, two have closest affinity with the carbon dioxide GRs and the other three with ORs.

Thus, functional annotation profiles identify a total of 17 isoforms for 15 potential additional GR genes. However, careful manual curation and phylogenetic analysis of these candidates would be necessary to confirm their correct exon structure and complete protein size, precise chemoreceptor family affiliation, and precise number of isoforms per gene.

#### IR computationally-identified candidate gene search and assessment

All IRs identified through manual curation (n=37) or by computationally-assigned name (11 genes with 21 isoforms) were assessed for their functional annotation profiles. Models identified by name had descriptions associated with the glutamate ionotropic receptor family (iGluR) and most (10 of 11) had 2-5 GO terms associated with this role. In contrast, the definitive IRs only retained a subset of this profile (2 terms: GO:0015276 for “ligand-gated monoatomic ion channel activity” as a molecular function and GO:0016020 for the plasma membrane as the cellular compartment). Furthermore, 35% of the definitive IRs did not have any functional annotation attributes (n=13: *Ir75g-Ir75j, Ir101-104, Ir106-108, Ir111-112*). Thus, although functional annotation is reasonably accurate for IR-associated families, there is no unique functional annotation profile that can reliably identify all definitive IRs.

Nonetheless, we used a two-tier GO term search strategy to identify all other gene models in the OGS v2.0 with similar functional attributes. First, for the GO terms shared by most definitive IRs, we recovered 3 additional genes with GO:0015276 (whereas the plasma membrane attribute, alone, is insufficiently specific as a search criterion). Second, we considered the three additional terms shared by most named candidates: GO:0005216 (“monoatomic ion channel activity”, molecular function), GO:0006811 (“monoatomic ion transport”, biological function), and GO:0038023 (“signaling receptor activity: defined as receiving an extracellular or intracellular signal and transmitting it inside the cell to trigger a change in cell activity”, molecular function). Although “signaling receptor activity” alone was too generic (*e.g.*, returning hits for Toll-class receptors), 97 isoforms for 71 genes had at least one of the two “monoatomic ion” GO terms, and these were considered further.

All curated (n=37), named (n=11), and GO-retrieved (n= 3 and 71) candidates were evaluated by phylogenetic analysis, using the single longest isoform <2000 aa (consistent with expected IR sizes and with the phylogenetic workflow, reducing the GO-retrieved fraction to 3 and 67 proteins). Using the workflow at Phlyogeny.fr [34], several different sequence alignment [10, 29, 33] and maximum likelihood-based phylogenetic programs [14, 26, 38] were used (see Table S3) on the complete set of proteins and several selected subsets, to robustly determine consistent tree topologies. The three first-pass GO candidates all belonged to IR or iGluR families, supporting this search strategy and these proteins’ inclusion. As expected, many of the second-pass GO candidates belonged to non-IR families associated with diverse ion transport and neuroreceptor activities, and long-branch outgroup clades of these proteins were selectively pruned and omitted in iterative tree assessments.

Ultimately, we identified two strong candidates as additional IRs – one by name, one in the first-pass GO search – with closest sequence similarity with either the Ir41a-c clade or the Ir113/Ir75a-j clade, respectively (Fig. S1; Table S6). Additionally, two second-pass GO candidates were consistently assigned to IR clades with FastTree and IQ-Tree phylogenetic inference programs, admittedly with long branches (Fig. S1), although in RAxML analyses these candidates were only among outgroups to the overall iGluR and definitive IR clade.

Lastly, original curation in the OGSv1.2 suggested that two IRs might be pseudogenes (*Ir102* and *Ir108*). In the current OGS, these models are represented by intact open reading frames encoding proteins of 593 and 462 aa, respectively, and they modeled well in the phylogenetic analyses. In the OGSv2.0, the average protein size of the other 35 definitive IRs is 608 aa. It thus remains possible that the current protein-coding models of these two may be incomplete, and equally that the four new computationally-generated candidates (sizes of 417-566 aa) may also be incomplete. Whether this is due to model structure limitations or genuine mutational truncations remains to be investigated in future analyses.

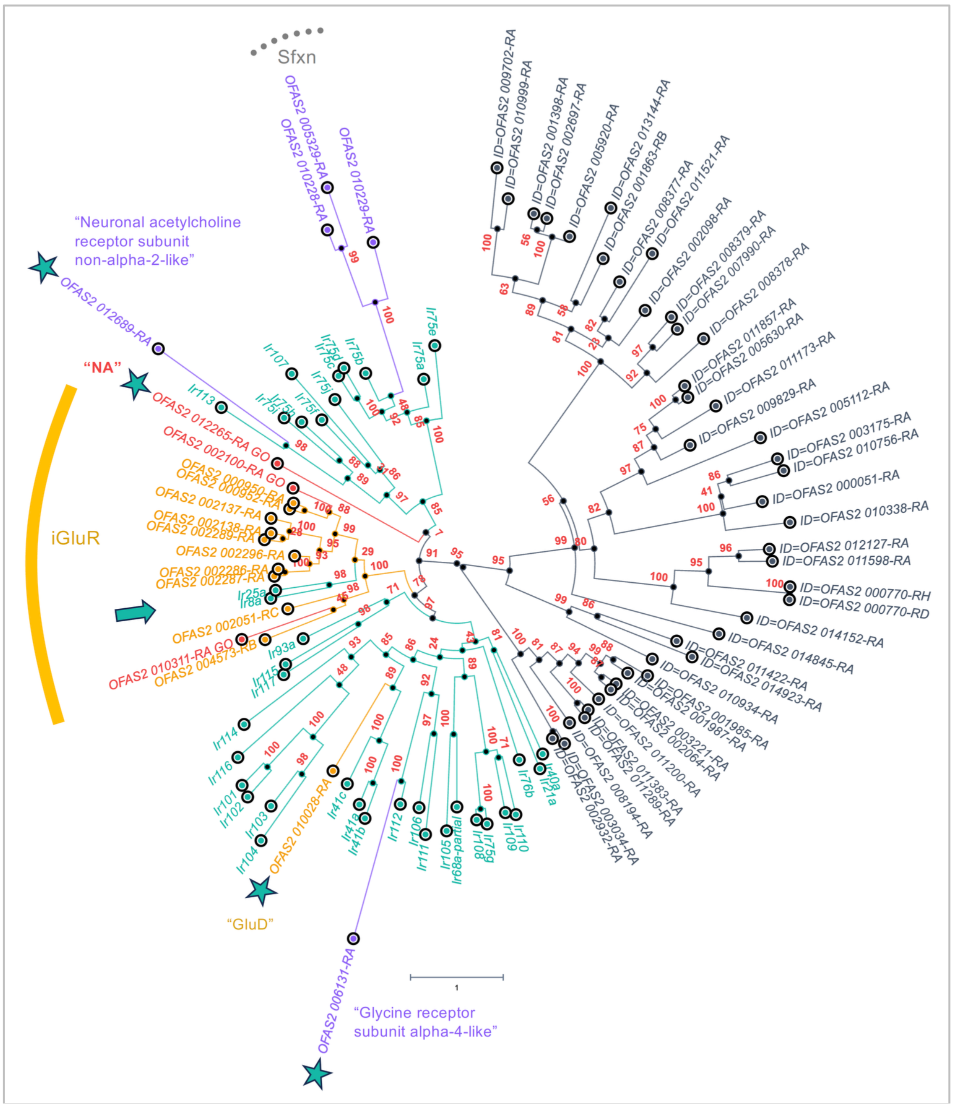

**Figure S1. Phylogenetic assessment of candidate IRs identified computationally**.

Approximately-maximum-likelihood phylogenetic tree of curated IRs (teal, n=37) and candidates identified by text description (orange, n=11) or GO profile (group 1 (n=3): red; pruned group 2 (n=46), candidates: purple, outgroups: black). The single largest isoform is included per gene, except where two isoforms of different sizes represent the diversity of ten isoforms for OFAS2_000770 (Para: Sodium voltage-gated channel paralytic). Tree of 97 proteins generated with the default pipeline settings at Phylogeny.fr (pipeline Phylogeny v2.0 [34]: sequence alignment with MAFFT v7.526 [29], alignment curation with ClipKIT v2.11.4 [10], tree generation with FastTree v2.2.0 [14]).

Canonical iGluR proteins are indicated by a solid orange arc (kainate and NMDA families). Curated IRs with known close homology with the iGluR class, Ir8a and Ir25a [56], are indicated by a teal arrow. Three sideroflexin (Sfxn) proteins form a long-branch clade (grey dashed arc) among the IRs, although they are conserved transmembrane mitochondrial proteins and thus not viable IR candidates. Genuine candidate IRs are marked with teal stars, and their computationally assigned names are indicated (from EGAPx or Orthologer: see Note S1; “NA”: uncharacterized protein).

#### The OR repertoire: one-third each curated, automatic, expected/missing

In the OGSv1.2, 120 genes and 121 proteins were manually curated for the ORs, as well as *OrCo* (Table S6). In the new OGSv2.0, a total of 48 ORs were manually curated: 38 re-curated and 10 new genes designated as *Or121-130*, continuing with previous consecutive numbering. These were identified by tBLASTn-based sequence similarity in the new genome assembly, using the curated OR proteins from the OGSv1.2 (the offline, manually stitched protein models that overcome assembly fragmentation, split-model limitations). For the new ORs, the new annotated proteins were used in turn as tBLASTn queries back against the old genome assembly, to confirm that they were genuinely new additions to the OR repertoire, rather than previous models that had failed to lift-over map onto the new genome assembly.

During the course of these analyses, we found that EGAPx predictions of OR genes were over five times more reliable than for GRs (Fig. S2: “good”), possibly due to a lack of isoform complexity, and therefore ORs were not comprehensively re-annotated. Thus, the three-pronged search strategy (name, alias, GO profile) to identify OR genes among automatically predicted models was essential for gauging the size of the OR repertoire.

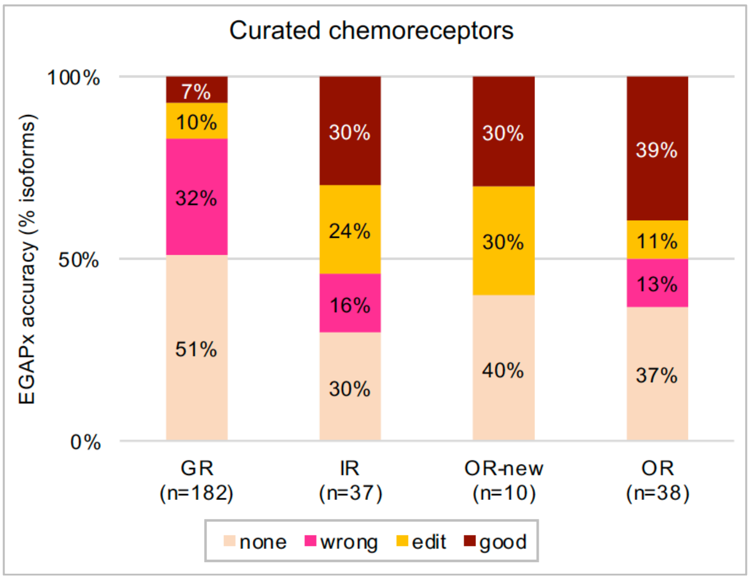

**Figure S2. EGAPx performance on all classes of curated chemoreceptor models.**
Data for the GRs and IRs, which were comprehensively re-annotated, are reproduced from main text Fig. 1H. Only a subset of ORs was curated: 38 re-annotated and 10 new models. The fraction of good or acceptable (“edit”) EGAPx predictions was poor for the GRs (17%) and moderate for the IRs (54%), newly curated ORs (60%), and previously-curated ORs (50%).

Among automatic gene predictions, a text search for “odorant” returned 71 models for 60 distinct genes. These were assessed by full gene name/ description (*e.g.*, to exclude odorant binding proteins) and by BLASTp and Conserved Domain BLAST searches at GenBank to confirm sequence similarity with documented OR proteins and to ascertain the presence of the expected seven-pass transmembrane domain of these receptors [63]. Overall, the name search recovered 33 candidate OR genes (of which a single gene had one additional isoform that only differed in UTR sequence): 14 known ORs (curated in OGSv1.2 but that had failed to lift-over map onto the new assembly), and 19 new additional ORs. However, global phylogenetic analyses and overlapping functional annotation profiles suggests that two of these have closer affinity with the carbon dioxide GRs (as noted above). Two additional new OR genes (identified by tBLASTn sequence similarity, despite a designation as “uncharacterized protein”) and 4 known ORs that had lift-over mapped but lacked an automatic model were also identified in tandem with the named models, and these were incorporated into the OGS.

Next, automatically generated, EGAPx-derived models that have an alias for a previously curated OR gene, due to successful lift-over mapping, were also identified, during which the second known isoform for *Or88* was also added, yielding a further 19 models for 18 known OR genes.

Third, the functional annotation attributes (Note S2) were reviewed for a diverse set of ten ORs (exemplar ORs: *Orco* as a highly conserved OR with 1:1 orthology across species; 6 newly manually curated ORs; and 3 automatic models identified by name, of which 2 have an alias attribute for a previously curated OR gene), leading to the identification of a suite of six co-occurring GO terms (Table S7). Of the six terms, the molecular function term “olfactory receptor activity” (GO:0004984) was chosen to be strictly required for comprehensively identifying candidate ORs through GO functional annotation. This approach recovered a further 20 models for 19 genes (7 previously known and 13 new, of which one new gene encodes two distinct protein isoforms).

**Table S7. Odorant receptor protein functional annotation profile.** These gene ontology terms consistently co-occurred among ten selected ORs (see text).

| GO term ID | Class | Description |
| --- | --- | --- |
| GO:0004984 | molecular function | olfactory receptor activity: defined as combining with an odorant and transmitting a signal across the cell membrane to initiate a change in cell activity |
| GO:0005549 | molecular function | binding to an odorant; linked to the sensory perception of chemical stimuli and the G protein-coupled receptor signaling pathway |
| GO:0007608 | biological process | sensory perception of smell |
| GO:0050911 | biological process | detection of chemical stimulus involved in sensory perception of smell |
| GO:0005886 | cellular component | defines the plasma membrane as a cellular component |
| GO:0016020 | cellular component | a lipid bilayer along with all the proteins and protein complexes embedded in it and attached to it |

Lastly, for promising candidate ORs (with sequence similarity to known ORs and/or a documented transmembrane domain) that were small compared to the expected size of 350-400 aa, a second-pass manual annotation was done in Apollo to improve 19 OR models (3 from the alias search, 14 from the named search, 2 in tandem with other ORs). These improved protein sequences were also incorporated into the OGS and furthermore used in phylogenetic assessments of all ORs identified by all strategies.

In sum, despite only partial re-annotation of ORs (unlike for the GRs and IRs), the combined yield of curated and automatically predicted ORs is comparable to that in the previous OGSv1.2, attesting to the value of relying on automatic predictions for 61% of all ORs in the OGSv2.0 (Table S8). Nonetheless, 37% of previous ORs that were re-annotated had no EGAPx predicted model (Fig. S2). Also, of the 76 automatically predicted models (Table S6), in fact 31% were new models – without counterpart in the OGSv1.2. Hence, a total of 39 previously curated ORs in the OGSv1.2 are not represented in the OGSv2.0. As 9% of automatic and 10% of curated ORs in the OGSv2.0 were found to have OGSv1.2 counterparts that had failed to lift-over map onto the new assembly, and as no sought

OGSv1.2 chemoreceptors were absent, it is highly likely these 39 “missing” ORs from the OGSv1.2 are in fact present in the genome assembly but lacked an EGAPx prediction. Thus, in future analyses, probable recovery of these ORs would raise the total OR repertoire to an estimated 163 genes in a future OGS update (Tables S6, S8).

**Table S8. Odorant receptor family size extrapolation by all search strategies.** Counts are for unique genes/ total isoforms, where the latter are relevant.

| Method | Known OR from OGSv1.2 | Newly identified candidate OR in OGSv2.0 | Total |
| --- | --- | --- | --- |
| Manual curation | 38 | 10 | 48 |
| Tandem identification (tBLASTn) | 4 | 2 | 6 |
| Name search | 14 | 17 | 31 |
| Alias search | 18/19 | N/A | 18/19 |
| GO profile search | 7 | 12/13 | 19/20 |
| Missing (in OGSv1.2 but not in OGSv2.0) | 39 | N/A | 39 |
| Total present | 81/82 | 41/42 | 122/124 |
| Total expected | 120/121 | 41/42 | 161/163 |

#### Note S5. Transcription factor repertoire.

Transcription factors (TFs) are key components of various gene regulatory networks involved in morphological development and many other processes in insects. As *O. fasciatus* is a research model for studying the development and evolution of hemimetabolous insects, annotation of TFs was a key effort in generating the previous OGSv1.2 [56]. For the new genome assembly and OGSv2.0 resources, we have attempted to recover all previously characterized TFs, as well as expand the repertoire based on extensive manual curation, homology analyses, and functional annotation information. To identify potential TFs, we used BLAST to interrogate the new assembly with query sequences from OGSv1.2 TFs and additional sequences from curated lists of *D. melanogaster* and *Acyrthosiphon pisum* TFs [68]. Additionally, we considered OGSv2.0 proteins with selected GO term profiles (see Note S2; requiring at least one of the following five terms associated with DNA binding and transcription factor activity: GO:0003677, GO:0000981, GO:0003700, GO:0006355, GO:0043565). TFs were then assessed for presence and type of DNA binding domain (DBD) using GenomeNet’s Motif Search [32] and the InterPro database [25], leading to assignment to a specific TF family. Final TF status was assigned if a clear DBD was found and/or the sequence was a high match to a TF in *D. melanogaster* or *A. pisum* (based on tBLASTn e-values ≤e-10 and monophyletic topology with the curated orthologues in IQ-TREE analyses, after 10,000 ultrafast bootstraps, [26]). DNA-binding proteins that do not have specific regulatory roles, such as histones, polymerases, or epigenetic regulators (*e.g.*, acetylases, demethylases) were excluded.

In the new genome assembly ihOncFasc1.1, we have designated 710 genes as TFs, assigned to one of 67 different TF families, and with 385 (54%) having identifiable homologues in *D. melanogaster* (Fig S3, Supplementary Data File 1). (Note that a single TF is present in the assembly but was inadvertently omitted from OGSv2.0; it is scheduled for inclusion in a future update.) For comparison, in the previous OGSv1.2, 762 genes were identified as TFs, but only 189 (25%) of these had orthology predictions based on their DNA-binding specificities and their predicted DNA-binding motifs [56, 69].

Improvements in both dataset quality and analysis approach account for the net change in TF repertoire size compared to the previous OGSv1.2. As part of the general trend of substantially improved gene model length and completeness (Table 1 and Fig. 1F), TF genes were also lengthened, including some merging of previous OGSv1.2 TF models into single, larger genes in OGSv2.0. Overall, 608 TF genes in the new assembly represent 89% of previously recognized TFs (676 of 762), with loss of smaller, incomplete gene models and lower quality predictions.

Furthermore, we newly identified and assigned a further 101 new TFs, of which 63 were at least partially represented in the previous OGSv1.2, alongside 38 *de novo* TFs. In addition to the improvements in gene model completeness that now enable clear recognition of TF status (*e.g.*, complete DBD), these gains reflect the addition of specific TF families that had not been considered previously (Fig. S3). For example, the updated repertoire of TFs includes families, mostly represented by a single gene, such as a *big brother like* gene (OFAS2_014507) and *transcription factor B4* (OFAS2_007006). Also among newly characterized *O. fasciatus* TFs are orthologues to the potential developmental zinc finger genes *glass* and *zelda*, as well as the orthologues of the homeobox genes *Dorsal root ganglia homeobox*, *eyegone*, *intermediate neuroblasts defective*, *NK7.1*, *Optix*, and *rough.*

As in the previous OGS, the two largest superfamilies are the C2H2 zinc finger and homeodomain TFs, and these retain contrasting profiles for evolutionary conservation. We identify a total of 94 homeodomain TFs, including the CUT, PAX, POU, and PROX subfamilies, consistent with the size of repertoires reported in other insects [56]. In contrast, the rapidly-evolving C2H2 zinc finger proteins, which are often under positive selection for diversification [56, 61], had the fewest previous orthology predictions and in the current analyses dominated both the TFs without a specific homologue name (63% of unnamed TFs, designated as “uncharacterized protein”) and the newly recognized TFs (42%).

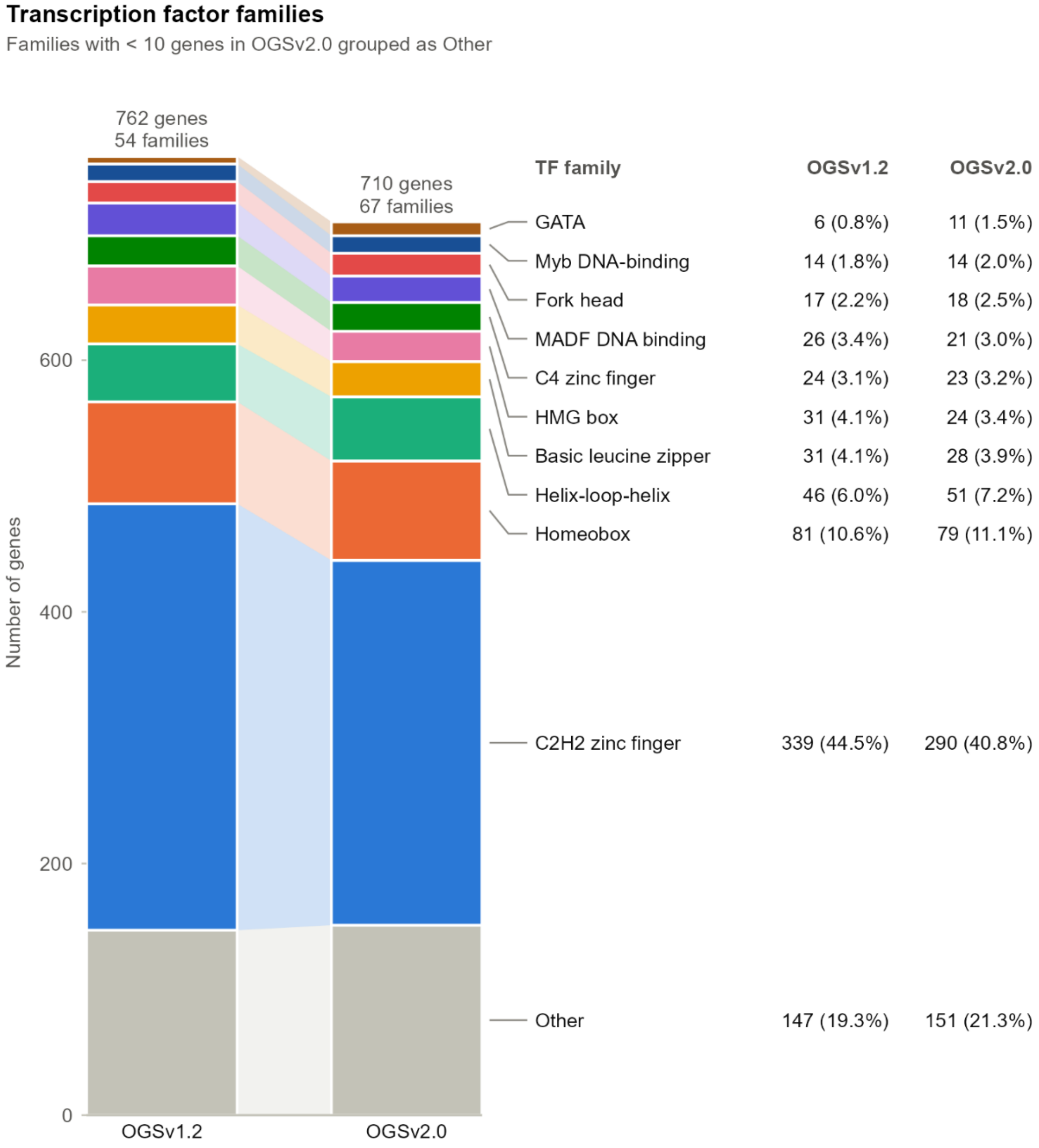

| TF family | OGSv1.2 | OGSv2.0 |
| --- | --- | --- |
| GATA | 6 (0.8%) | 11 (1.5%) |
| Myb DNA-binding | 14 (1.8%) | 14 (2.0%) |
| Fork head | 17 (2.2%) | 18 (2.5%) |
| MADF DNA binding | 26 (3.4%) | 21 (3.0%) |
| C4 zinc finger | 24 (3.1%) | 23 (3.2%) |
| HMG box | 31 (4.1%) | 24 (3.4%) |
| Basic leucine zipper | 31 (4.1%) | 28 (3.9%) |
| Helix-loop-helix | 46 (6.0%) | 51 (7.2%) |
| Homeobox | 81 (10.6%) | 79 (11.1%) |
| C2H2 zinc finger | 339 (44.5%) | 290 (40.8%) |
| Other | 147 (19.3%) | 151 (21.3%) |

**Figure S3. A comparison between the most abundant transcription factor families in both the old and new *O. fasciatus* genome assemblies.** While the ratios between most families remain the same (C2H2 zinc fingers are the most abundant family, followed by homeobox, then basic leucine zippers, etc.), there has been an overall reduction in the number of TFs due to OGSv1.2 gene models being combined in the more contiguous ihOncFasc1.1 assembly and omission of low-quality, incomplete previous gene models. In addition, manual curation of ihOncFasc1.1 has increased the number of *O. fasciatus* TF families by nearly 25%.

**A**

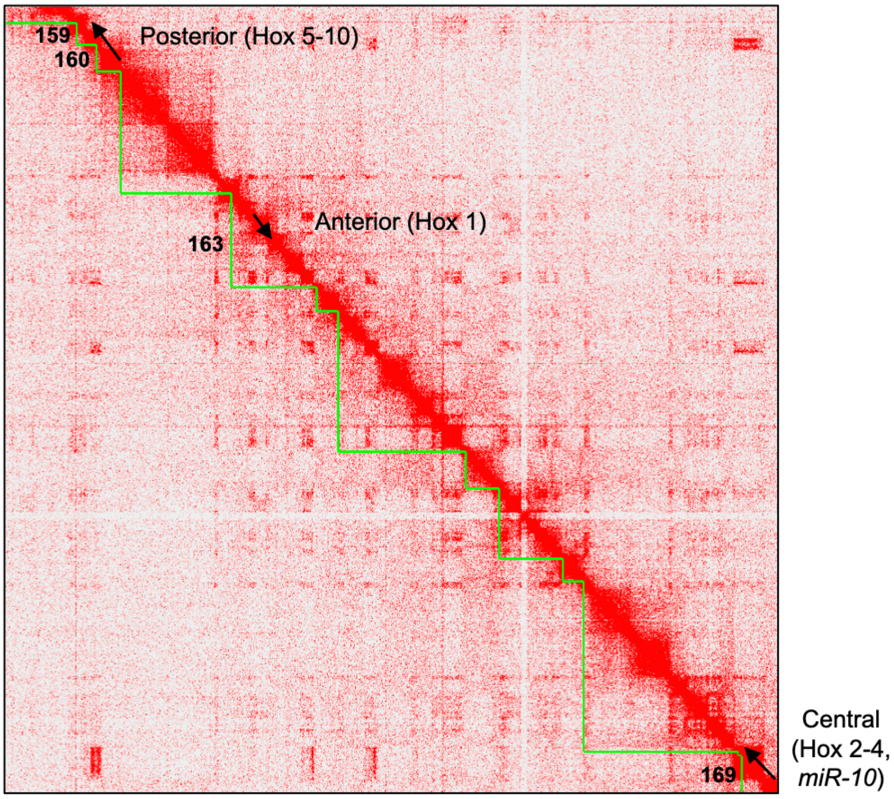

**B** Coverage after filtering low-quality mapping:

| Hox region | Mean Read Depth |
| --- | --- |
| Hox5-10 | 100.2 |
| Hox1 | 95.5 |
| Hox2-4, *miR-10* | 104.6 |

**Figure S4. Hox cluster assembly evidence: the cluster is complete but in an unusual arrangement.**

**(A)** Hi-C contact map for the region of chromosome 2 encompassing the Hox genes. Green outlines demarcate individual contigs, with the four Hox-containing contigs’ identification numbers indicated. Arrows indicate the transcriptional orientation of all genes in a given Hox gene region.

We find the expected ten genes and the syntenic microRNA *miR-10,* with gene model improvements compared to the previous assembly including an intact, complete protein-coding model of *fushi tarazu* (*ftz*), which was reported to be a pseudogene in the previous assembly and OGSv1.2 [56]. The six posterior cluster genes (*Scr, ftz, Antp, Ubx, abd-A, Abd-B*) occur together in the expected transcriptional orientation in a 2.80-Mb region that only additionally contains a few RNA genes and a gene encoding an uncharacterized protein. Similarly, the central-class genes (*pb, zen, Dfd*) and *miR-10* occur together in the expected relative transcriptional orientation in a 0.73-Mb region with no intervening genes. However, *Hox1/lab* occurs on the opposite strand, on a contig within the 15.65-Mb distance between the central and posterior genes’ clusters. Thus, the overall the syntenic arrangement and transcriptional orientation of Hox2-10 conforms to expectations for a single, intact insect Hox cluster, as has already been documented in Hemiptera (*Cimex lectularius*, [52]),

Hymenoptera (*Orussus abietinus*, [70]), and Coleoptera (*Tribolium castaneum*, [71]), among others. However, the placement of *Hox1/lab* and the large distance between the central and posterior Hox genes are unusual. Of note, the recovery of the same three distinct Hox loci (*Hox1, 2-4-mir-10, 5-10*) was also obtained in the short-read draft assembly for the fellow pentatomomorphan bug *Halyomorpha halys*, but the lack of overall linkage in that dataset is attributed to limited assembly contiguity with an older sequencing approach [53].

This Hox cluster configuration was robustly obtained with the current assembly ihOncFasc1.1 (PacBio HiFi and Hi-C data) and also when mapping either the draft genome’s short-read scaffolds [56] or the individual, curated Hox gene exons to the current assembly. The Hi-C contact map gives broad support for this arrangement. This arrangement was also obtained in a preliminary USDA draft assembly using independent PacBio HiFi data but the same Hi-C data (both PacBio datasets have been submitted to NCBI within BioProject accession number PRJNA1444127).

**(B)** Average coverage values of the three Hox cluster regions. High depth, high-quality mapping supports each region’s assembly.

**Table S9. Translation code for mitochondrial tRNAs.** Anticodon sequences were determined based on orthologous multiple sequence alignments and secondary structure predictions from two different webtools (see Table S3, [36, 37, 41, 42]), to ensure clear presentation of the anticodon sequence within the anticodon loop, and compared to prior insect data [72, 73].

| Gene/tRNA | Anticodon sequence | Codon sequence |
| --- | --- | --- |
| tRNA-Ala [a] | UGC | GCA |
| tRNA-Arg | UCG | CGA |
| tRNA-Asn | GUU | AAC |
| tRNA-Asp | GUC | GAC |
| tRNA-Cys | GCA | UGC |
| tRNA-Gln | UUG | CAA |
| tRNA-Glu | UUC | GAA |
| tRNA-Gly | UCC | GGA |
| tRNA-His | AUG | CAU |
| tRNA-Ile | GAU | AUC |
| tRNA-Leu | UAA | UUA |
| tRNA-Leu2 | UAG | CUA |
| tRNA-Lys | CUU | AAG |
| tRNA-Met [a] | CAU | AUG [b] |
| tRNA-Phe | GAA | UUC |
| tRNA-Pro [a] | UGG | CCA |
| tRNA-Ser | GCU | AGC [b] |
| tRNA-Ser2 | UGA | UCA [b] |
| tRNA-Thr | UGU | ACA |
| tRNA-Trp | UCA | UGA [c] |
| tRNA-Tyr | GUA | UAC |
| tRNA-Val | UAC | GUA |

Notes:

[a] Entire gene sequence shares 100% nucleotide identity with the orthologous gene in *Tropidothorax sinensis* (mitochondrial genome GenBank accession MW547017.1), a fellow member of the seed bug family Lygaeinae, for the tRNAs encoding Ala, Met, and Pro.

[b] The codon sequence is the same as for the standard (nuclear genome’s) translation code for Ser, Ser2, and Met (*cf*., note C, below). This conforms to the anticodon sequence used in closely related Hemiptera (infraorder Pentatomomorpha): in all cases this is the same as in *T. sinensis*; additionally, the nuclear code for the first serine (anticodon GCU) is used in the mitochondrial genomes of *Lygaeus* and Cydnidae species (accessions MF497725.1, KX505852.1, MH643815.1).

[c] In contrast, the translation code for tryptophan does use the expected invertebrate mitochondrial translation code, as in the NCBI “The Genetic Code” documentation (https://www.ncbi.nlm.nih.gov/Taxonomy/Utils/wprintgc.cgi#SG5, site last updated 23 September 2024; site last accessed 2 September 2026).

**A**

```
Ofas-12S   TTTTAAATTTATTTAGCTATAGTAAAATTAA-TTAGCTTTTAATTGTTATTTATATATAA
Tsin-12S   TTTTAGATTTACTTAGCTTTAATAAAAGAAGGTTAGCTTTAAATTGTTATTTATATATAA
           ***** ***** ****** ** *****  *  ******** *******************

Ofas-12S   ATTTAAGTGTTATTAATATTTCTAAATGATTAATATT--TAAGTAGTTTTTAATTTTAAT
Tsin-12S   ATTTTAGTGCAATTT-TGCCTCTAAATGATTAATTGTATTATGTAGTTTTTAATTTTAGT
           **** ****  ***  *   **************  *  ** **************** *

Ofas-12S   TTTTAAAGAAATTTAGAATTGGATAAATTTTTAAGGGGTGCAAAAGGTTGTGCCAGCATG
Tsin-12S   TTTTAAAGGAATTTAGAACTAGATAAATTTATTAGGAGTGCAAAAAGTTGTGCCAGCATG
           ******** ********* * ********* * *** ******** **************

Ofas-12S   TGCGGTTATACTTCTGGCTCAAGTTAATTTTATTGATTATTTGATTATTAATGTAGAATT
Tsin-12S   TGCGGTTATACTTCTAGTTCAAGTTAACTTTATTGATTATTAGATTTTTAATGTTAATTT
           *************** * ********* ************* **** *******  * **

Ofas-12S   T-AATTTAGACTTTAAGATTTAAGGTGAAATTTATTCTTAAATTAATAAATTTTGGTTTA
Tsin-12S   TTAATTTAAATTTAAAAAATTAAGGTGAAATTTATTTTTTAATTA---AATTTTGGTTTA
           * ****** * ** ** * ***************** ** *****   ************

Ofas-12S   ATTTATAATTTTAAAATCAATTTTTAAACTAGGATTAGATACCCTATTATTTTGATTGTA
Tsin-12S   ATTTATAATTTTAAAATCAATTTTTAAACTAGGATTAGATACCCTATTATTTTGATTGTA
           ************************************************************

Ofas-12S   AAGTGTTATCATATTATTAATAGTTATTTCTTTAAAATAAAAAGGCTTGACGGTAATTTA
Tsin-12S   ATATTATATCATATTATTAATAGTTATGTCTTTAAAATAAAAAGGCTTGACGGTAATTTA
           *  *  ********************* ********************************

Ofas-12S   ATCTTTTTAGAGGAACCTGTTCAGTAATTGATACTCCACGTTATATTTTACTTTAATTTA
Tsin-12S   ATCTTTTTAGAGGAACCTGTCCAGTAATTGATAGTCCACGTTATATTTTACTTTAATTTA
           ******************** ************ **************************

Ofas-12S   ACTTGTATACCTCTGTCAT--TGAATGTCTTATAAGGGTATTTTCTTTTATTTTTTTGAT
Tsin-12S   GCTTGTATACCTCTGTCATAGTGAATGTCTTATAAGGGTATTTTCTTTT-TTATTTTGAT
            ******************  **************************** ** *******

Ofas-12S   AAAAAATGTCAAGTCAAGGTGCAGTAATATTAAAGTTGAAATGGGTTACATTTTGTGTTG
Tsin-12S   AATAAATGTCAAGTCAAGGTGCAGCAATATTAAAGTTGAGATGGGTTACATTTTATGTT-
           ** ********************* ************** ************** **** 

Ofas-12S   ATAATTGGAAATTAAATATTATTATTTAATTG-AAATTGGATTTAAAAGTAAATATTATT
Tsin-12S   ATAATTGAAAACTTTTAATTTATATTTAAGTGGAAAATGGATTTAAAAGTAAACATTATT
           ******* *** *    ***  ******* ** *** **************** ******

Ofas-12S   TATTT-ATAATTTTGATTTTAGCTCTAAATTATGTACATATCGCCCGTCACTCTCATAAT
Tsin-12S   TATTTTATAATTTTGATTTTAGCTCTAAATTATGTACATATCGCCCGTCACTCTCATAAT
           ***** ******************************************************

Ofas-12S   TAATATGGGATAAGTCGTAACAAAGTAATTTTACTGGAAAGTGAAATTAGAATAT
Tsin-12S   TAATATGGGATAAGTCGTAACAAAGTAATTTTACTGGAAAGTGAGGTTAGAATAT
           ********************************************  *********
```

**B**

```
Ofas-16S   TTAATTATAAGTTTATTTTTTTTATAAATT-ATTTTAAATAAAATAATAAATAAATTAGT
Tsin-16S   TTAATTATAAATTTATTTTTAAAGTTCTTTTAATTTAATTAAAATAATATCAAAATTAGT
           ********** *********    *   ** * ***** **********   ********

Ofas-16S   ATATTTTATAGAAATTTATTTATTTAATTATAGATTATTGTACTGTAAAGGGTTAATATT
Tsin-16S   ATAGTTTATTGAAATTTTAATATTTAATTATAGTTTATTGTACTGTGAAGGATAATTATA
           *** ***** *******   ************* ************ **** * * *** 

Ofas-16S   AATTAAATATAAGTATGATTTATATTCATTACCTTTTGTATCAGGGTTTATTAAAAATT-
Tsin-16S   AATTAAGTAAAAGTATGATTTATATTCATTACCTTTTGTATCAGGGTTTATTAATTATTT
           ****** ** ********************************************  *** 

Ofas-16S   AATAAATATTTATTAATCCCGAAATTAAAAGAGATAATTATAAATGATTATTTTTGTGAT
Tsin-16S   AATAAATATTTATTTTTCCCGAAATTAAAAGAGATAATTATAAATGATTATTTTTGTGTC
           **************  ******************************************  

Ofas-16S   AAAAAGATTGTTAATTTATAATTAGGGGTTATATGCTATTCAATTTTAAATATCTGGTTT
Tsin-16S   AAAACGATTGTTAATTTGTAATTAGAGGTTATATGCTATTCAATTTTAAATATCTGGTTT
           **** ************ ******* **********************************

Ofas-16S   TTTAATAAATGAATTTAATTCATAATTATTAGAGTTATTAAGGACTTTGATTTTTATTAA
Tsin-16S   CTTAATAAATGAATTTAATTCAGAATTATTAATGTTATTTATTATATTTATTGTAAATAA
            ********************* ********  ****** *  *  ** *** * * ***

Ofas-16S   TTTAATAATTAAAGATTATAAGGGATTAGCTTTATAGTTATTATATAAATATTGAATTAT
Tsin-16S   TTTGATAATTTAATATTATATGGGATTAGCTTTATAATATTAATAAAAATATT-ATTTAA
           *** ****** ** ****** *************** *  * *** ******* * *** 

Ofas-16S   TTTATTTATTGTAGGCTTGATAATAGCCATCAAGAAATTTTGTTATAATTTATTTTATAA
Tsin-16S   TTTATTTTTTGTAGGCCTGATAATAGCCATCAAGAAATTTTGTTATAATTTATTTTATTA
           ******* ******** ***************************************** *

Ofas-16S   GAATTTTTATTTATTTGATTATTTTATTTTTATATTAAAATGATATGAAAAATTGTATAT
Tsin-16S   TTTGATTTATTTTATATTATATTTTATTTATATATTAAGATGATGCATAAAATTTTTCTT
                *******  *    ********** ******** *****    ****** *   *

Ofas-16S   TATATGAAATAATGATAGAATTAGTAGTATTTTTAATTTAAATATAGGAATTCGGCAAAT
Tsin-16S   TGCATGAAAAAATGATAAAATTAGTAGTAATATAAAATTAAATATAGTAATTCGGCAATT
           *  ****** ******* *********** * * ** ********** ********** *

Ofas-16S   TTTATTTTCGCCTGTTTAACAAAAACATGTCCTATAGAATTTAATTTTAGGTTTAATCTG
Tsin-16S   TTTATTTTCGCCTGTTTAACAAAAACATGTCCTATAGATTTTAATTTTAGGTCTAATCTG
           ************************************** ************* *******

Ofas-16S   CTCAATGATTAATTTTAAATAGCCGCAGTATTTTGACTGTGCAAAGGTAGCATAATCATT
Tsin-16S   CTCAGTGATTGATTTTAAATAGCCGCAGTATTTTGACTGTGCAAAGGTAGCATAATCATT
           **** ***** *************************************************

Ofas-16S   TGTCTCTTAATTGGAGGCTTGTATGAATGATTGGACGAAAAATAGGCTTTCTTTATTTAA
Tsin-16S   TGTCTTTTAATTGGAGGCTTGTATGAATGATTGGACGAAAAATAGACTTTCTTTATTTAA
           ***** *************************************** **************

Ofas-16S   TTTTTATAAATTTAATTTTTTAGTTAAAAAGCTAAAATTTTTTTGTAAGACGAGAAGACC
Tsin-16S   TTATT-TGAATTTAATTTTTAAGTCAAAAAGCTTAAATTTTTTTGTAAGACGAGAAGACC
           ** ** * ************ *** ******** **************************

Ofas-16S   CTATAGAATTTTATTTTTAATTTTAT-TATTTTTTTATTTT-AACTTAAATAATAAAATT
Tsin-16S   CTATAGAATTTTATTTTAATTTAAATATATTTTTTTATTTTTAATTTAAAGTATTTAAAT
           ***************** * **  ** ************** ** *****  **  ** *

Ofas-16S   AAAAATTTGGTTGGGGTGACTATGAAATTTCATTAACTTTCATTTATAATTTTCATTAAT
Tsin-16S   TAAAGTTTGGTTGGGGTGACTATGAAATTTCAGTAACTTTTATTTAATTATTTCATTAAT
            *** *************************** ******* *****    **********

Ofas-16S   TTATGTTTAATATTGATCCTTTATTATGGATTAGAAGATTAAATTACCTTAGGGATAACA
Tsin-16S   TTATGTT-ATTTTTGATCCTGTTTTATGGATTATAAGATTAAATTACCTTAGGGATAACA
           ******* * * ******** * ********** **************************

Ofas-16S   GCGTAATTTCTTTGGAGAGTTCTTATTGATAAAGGAGTTTGCGACCTCGATGTTGGATTA
Tsin-16S   GCGTAATTTCTTTGGAGAGTTCTTATTGATAAAGGAGTTTGCGACCTCGATGTTGGATTA
           ************************************************************

Ofas-16S   AAATAAGATTTTGGTGTAGGTGCTAATTTTCTAGGTCTGTTCGACCTTTAATTTTTTACA
Tsin-16S   AAATTAGATTTTGGTGTAGGTGCTGATTTTCTAGGTCTGTTCGACCTTTAAATTTTTACA
           **** ******************* ************************** ********

Ofas-16S   TGATCTGAGTTCAGACCGGCGTGAGCCAGGTTGGTTTCTATCTACAATT-AAATTTAATA
Tsin-16S   TGATCTGAGTTCAGACCGGCGTGAGCCAGGTTGGTTTCTATCTACAATTGAAATTTAATA
           ************************************************* **********

Ofas-16S   TTTTAGTACGAAAGGACCAAATATTAATAATAATTATTTTAAAT-TTGATTAATAATA
Tsin-16S   TTTTAGTACGAAAGGACCAAATATTAATAATATTTATTTATTTTATTGATTAATAATA
           ******************************** ******    * *************
```

**Figure S5. Sequence alignments for the mitochondrial rRNA genes**.

Alignments were generated with ClustalW, at https://www.genome.jp/tools-bin/clustalw (last accessed 24 September 2026), using the *O. fasciatus* OGSv2.0 data and that for the fellow lygaeid bug *Tropidothorax sinensis* (sequence obtained from GenBank accession MW547017.1). **(A)** 12S rRNA (90.5% nucleotide identity), **(B)** 16S rRNA (89.0% nucleotide identity).
